# Transposable elements alter the variability rather than the mean of adjacent gene expression in *Drosophila*

**DOI:** 10.64898/2026.12.11.773359

**Authors:** Rong Guo, Harsh G. Shukla, Yuh Chwen G. Lee

## Abstract

Transposable elements (TEs) are widespread “genomic parasites” whose activity is commonly suppressed by host-directed enrichment of repressive epigenetic marks. While this epigenetic silencing prevents TE replication, repressive marks at silenced TEs frequently spread into adjacent sequences, impairing host fitness across diverse organisms. Intriguingly, studies have found no consistent reduction in the expression level of genes near silenced TEs, raising the question of where the fitness cost of this inadvertent spreading of repressive marks originates. Because the spreading of the same repressive marks from constitutive heterochromatin is known to be stochastic and differs between cells, we hypothesized that this TE-mediated effect instead increases cell-to-cell variability in the expression (expression noise) of adjacent genes, thereby impairing host fitness. Using single-nucleus transcriptomic data from *Drosophila* adult tissues in the Fly Cell Atlas, we compared the expression mean and noise of genes near and far from TEs. Consistent with bulk-transcriptomic studies, TEs were not associated with reduced mean expression. In contrast, genes near TEs consistently showed higher expression noise across tissues and cell types. This effect was stronger for RNA-based TEs known to induce more extensive spreading of repressive marks, suggesting an epigenetic origin. Moreover, evolutionarily young TEs were associated with larger increases in the expression noise of neighboring genes, indicating selection against TE-mediated increases in expression noise. Together, our findings suggest that TE-associated epigenetic effects may destabilize nearby gene expression without reducing its mean, highlighting increased expression noise as an underappreciated consequence of TE insertions and a potential target of selection.

## Introduction

Transposable elements (TEs) are genetic elements that replicate and move within host genomes (Fedoroff 2012). They are found in nearly all eukaryotes (Wells and Feschotte 2020) and make up roughly half of the human genome (Nurk et al. 2022). Their prevalence, however, reflects not benefits to the host, but their remarkably successful selfish replication (reviewed in Doolittle and Sapienza 1980; Orgel et al. 1980). In fact, both the movement and the mere presence of TEs can reduce host fitness. TE insertions can disrupt functional sequences (Finnegan 1992; Maksakova et al. 2006), and TE copies dispersed across the genome can mediate ectopic recombination, compromising genome stability (Montgomery et al. 1991; Startek et al. 2015). Beyond these effects on genome structure, TEs can act as ectopic regulatory elements that alter the expression of nearby genes (Chuong et al. 2017; Fueyo et al. 2022), and TE-encoded proteins can themselves impair cellular functions (Belancio et al. 2010). Understanding how the selfish replication of TEs is contained in host populations is therefore critical.

Classical population genetic models predict that the abundance of TEs in host populations is determined by a balance between the increase in TE copy number through replicative transposition and TE removal from the population through selection against TEs’ harmful effects (reviewed in Charlesworth and Langley 1989; Lee and Langley 2010; Barrón et al. 2014). These two forces are dependent on a shared molecular process, namely the epigenetic silencing of TEs (reviewed in Slotkin and Martienssen 2007; Choi and Lee 2020). Though different in molecular details, epigenetic silencing of TEs usually involves small RNA-directed enrichment of repressive marks, such as DNA methylation or H3K9me2/3, at TE sequences, which suppress TE transcription and thus replication (Kuramochi-Miyagawa et al. 2008; Sienski et al. 2012; Le Thomas et al. 2013; McCue et al. 2015). Although this epigenetic silencing effectively limits TE proliferation and is generally considered beneficial to hosts, these repressive marks have been widely observed across systems to spread from silenced TEs into adjacent sequences, including actively transcribed genes (Rebollo et al. 2012; Sienski et al. 2012; Pezic et al. 2014; Lee, 2015; Quadrana et al. 2016; Choi and Purugganan 2018, reviewed in Choi and Lee 2020; Huang et al. 2022; Coronado-Zamora and González 2025; Rezvykh et al. 2026). Importantly, population genetic analyses have found that TEs with such inadvertent epigenetic effects are more strongly selected against (Lee, 2015; Lee and Karpen 2017; Choi and Purugganan 2018; Huang et al. 2022), suggesting that the spreading of repressive marks from silenced TEs likely impairs host fitness.

Because the enrichment of repressive marks is typically associated with reduced gene expression (reviewed in Pikaard and Mittelsten Scheid 2014; Allis and Jenuwein 2016), one possible fitness cost associated with TE-mediated spreading of repressive marks is the suppression of nearby gene expression. Case studies of both transgenic (Sentmanat and Elgin 2012) and naturally occurring (Guio et al. 2014, 2018) TE insertions support this possibility, showing that specific TE insertions can induce the enrichment of repressive marks in flanking regions and reduce the expression of adjacent genes. However, whether such effects consistently reduce the expression of nearby genes at the genome-wide scale remains unclear. Genome-wide studies in *Drosophila* and plants have found that TEs, especially those close to genes or within gene span, are predominantly associated with reduced expression of neighboring genes (Hollister and Gaut 2009, Cridland et al. 2015; Uzunović et al. 2019). Yet, these studies did not directly analyze and thus could not attribute the expression-reducing effects to TE-mediated spreading of repressive marks. When the influence of TE-mediated spreading of repressive marks was examined directly, however, a less consistent picture emerged. In *Drosophila* ovarian cell culture, spreading of repressive marks from silenced euchromatic TEs has been shown to extend into, and reduce the expression of, *some* neighboring genes, an effect dependent on host machinery that epigenetically silences TEs (Sienski et al. 2012). Nevertheless, the same *Drosophila* cell culture study and other genome-wide studies in *Drosophila* tissues have found that, for many TEs, H3K9me3 enrichment extending into nearby genes has limited effects on gene expression (Sienski et al. 2012), is about as likely to be associated with increased as with decreased expression (Lee and Karpen 2017; Huang et al. 2022), or affects expression only when TEs are within gene span (Rezvykh et al. 2026). In other cases, reduced expression of genes adjacent to TEs could not be consistently attributed to TE-mediated enrichment of repressive marks (Coronado-Zamora and González 2025). Similar observations have been reported in other systems, where TE-associated enrichment of repressive marks lacks consistent directional effects on the expression of neighboring genes genome-wide (Quadrana et al. 2016; Stuart et al. 2016; Choi and Purugganan 2018). These findings raise an important unresolved question: if TE insertions that induce the spreading of repressive marks are selected against, what regulatory consequences underlie their fitness costs?

One possibility is that TE-mediated spreading of repressive marks reduces nearby gene expression only in a subset of tissues or cell types. Silenced euchromatic TEs are enriched for the same repressive marks that define constitutive heterochromatin, and the spreading of these marks from constitutive heterochromatin varies across developmental stages and tissues (Lu et al. 1996, 1998). If TE-mediated suppressing effects on the mean expression of adjacent genes are indeed restricted to particular tissues or cell types, they could have been obscured in previous studies that profiled whole embryos (e.g., Lee and Karpen 2017; Huang et al. 2022) or bulk plant tissues (e.g., Quadrana et al. 2016; Stuart et al. 2016; Choi and Purugganan 2018). Alternatively, the spreading of repressive marks from constitutive heterochromatin into euchromatin is known to be highly stochastic, producing variable silencing of affected euchromatic genes across cells (reviewed in Girton and Johansen 2008; Elgin and Reuter 2013). If the spreading of repressive marks from silenced euchromatic TEs also affects nearby genes stochastically, such an effect may increase cell-to-cell variability in expression, or so-called expression noise (Gowen and Gay 1934; Raj and Oudenaarden 2008). Several lines of evidence suggest that expression noise is generally deleterious, offering a possible explanation for why TE-mediated increase in expression noise, if it exists, should be selected against. Earlier studies have found negative associations between genes’ essentiality and expression noise, suggesting selection minimizing expression noise (Fraser et al. 2004; Newman et al. 2006; Batada and Hurst 2007; Lehner 2008). Reporter-based studies in yeast further found that increased expression noise is detrimental, especially when mean expression is near the fitness optimum (Metzger et al. 2015, Duveau et al. 2018), and that the fitness cost of increased expression noise is comparable to that of changes in mean expression (Schmiedel et al. 2019). Beyond single-celled organisms, expression noise can also affect fitness in multicellular organisms, for example by altering cell-state transitions and compromising developmental robustness (Symmons and Raj 2016; Eling et al. 2019), and must therefore be tightly controlled (Arias and Hayward 2006; Symmons and Raj 2016). Together, these findings suggest that TEs could reduce host fitness by increasing the expression noise of adjacent genes through the stochastic spreading of repressive marks, a previously unexplored possibility.

In this study, we leveraged the Fly Cell Atlas (Li et al. 2022), a single-nucleus RNA-sequencing resource consisting of multiple adult *D. melanogaster* tissues, to systematically investigate how TEs’ epigenetic effects are associated with both the mean and the noise of adjacent gene expression across tissue and cell types. To enable accurate identification of TE insertions, we first generated a chromosome-level genome assembly of the strain used for most of the Fly Cell Atlas data. Focusing on TEs located outside gene spans (intergenic TEs), we compared the mean and variability of expression between genes adjacent to these TEs and genes far from TEs, and only found significant differences for the latter. We further tested whether the observed TE-associated effects on expression noise are stronger for TE classes previously shown to cause more extensive spreading of repressive marks, and whether differences in chromatin environment contribute to varying effects between tissues. Finally, because TEs with stronger deleterious effects are expected to be removed from populations more quickly, we examined whether evolutionarily young TEs are associated with greater increases in the expression noise of adjacent genes, as expected if such effects are subject to purifying selection. Together, our findings suggest a previously overlooked mechanism by which TEs may be deleterious, specifically by increasing the cell-to-cell variability of nearby gene expression.

## Results

### Chromosome-level genome assembly allows accurate identification of TEs

TE profiles, including the number, type, family, and particularly the genomic locations of TE insertions, can vary considerably among *D. melanogaster* strains (Cridland et al. 2013; Rahman et al. 2015; Rech et al. 2022) and even between stocks of the same strain maintained in different laboratories (Rahman et al. 2015; Emerson, 2026). The TE profile of the w¹¹¹⁸ strain used to generate the Fly Cell Atlas data (Li et al. 2022) is therefore expected to differ from that of the *D. melanogaster* reference genome (*y*¹; *cn*¹ *bw*¹ *sp*¹ strain; (Hoskins et al. 2015)), and possibly from w¹¹¹⁸ stocks maintained elsewhere. Accordingly, to accurately identify genomic positions and distances to nearby genes of euchromatic TEs, we generated a genome assembly from the same w¹¹¹⁸ stock used for 13 adult tissues of Fly Cell Atlas single-nucleus transcriptome data. We acquired the strain from the Fly Cell Atlas team, sequenced it with PacBio HiFi reads to an average coverage of 24X (mean read length: 13,788 bp), and assembled the genome using hifiasm (Cheng et al. 2021; see Materials and Methods). The resulting assembly comprised seven scaffolds corresponding to the major chromosomes, with a total size of 151.1 Mb and an N50 of 26.9 Mb. We then identified TE insertions in the assembly using Earl Grey (Baril et al. 2024) and assigned each insertion to a TE family by alignment to a well-curated library of canonical TEs (see Materials and Methods). After removing TEs that are in heterochromatin regions or shorter than 500 bp, we retained 643 annotated euchromatic TEs. These insertions were distributed across all major chromosome arms, with relatively similar numbers across chromosomes (**Figure S1A**) and with 51.01% located within introns and 39.97% between genes (intergenic**; Figure S1B**). LTR TEs (RNA-based TEs) were the most abundant class, followed by non-LTR TEs (RNA-based TEs) and Terminal-Inverted Repeat (TIR) TEs (DNA-based TEs; **Figure S1C**). Among intergenic TEs located within 50 kb of a protein-coding gene, most were within 20 kb of the nearest gene, with few located farther away (**Figure S1D**). Overall, this strain-specific assembly provides the foundation for investigating the potential effects of TEs on nearby gene expression across tissues and cell types.

### Intergenic TEs have no consistent effect on the mean expression of adjacent genes across tissues

If TEs reduce nearby gene expression through the spreading of repressive marks, genes located near TEs are expected to have lower expression than genes without nearby TEs. To test this, we classified genes as TE-adjacent if they had at least one intergenic TE within 20 kb upstream or downstream, considering only the nearest TE for each gene (see Materials and Methods), and as background genes if they had no TEs within the gene span or within 20 kb upstream or downstream. We chose this distance threshold because we previously observed that TE-associated spreading of repressive marks could extend up to 20 kb from a TE insertion (Lee and Karpen 2017). We focused on intergenic TEs here to minimize the potential effects of TEs located within gene bodies on transcription (Kaer et al. 2011), and analyzed intronic TEs separately (see below).

Across 13 adult tissues, including appendages (antenna, haltere, leg, proboscis and maxillary palps, and wing), body parts (body, body wall, head, heart, and gut), and reproductive organs (ovary, testis, and male reproductive glands), we estimated the mean expression of each TE-adjacent and background gene as its average expression across all cells within each tissue (see Materials and Methods). Because lowly expressed genes are more susceptible to technical dropout and stochastic sampling noise in single-nucleus RNA-seq data, which can yield unreliable expression estimates, we filtered out genes with low or extremely low expression based on modEncode RNA-seq data (Brown et al. 2014) or, for tissues lacking corresponding modEncode data, a machine-learning approach (see Materials and Methods). It is worth noting that the modEncode data were generated from a different *D. melanogaster strain* (Oregon R), whose TE insertion locations should differ from those of the Fly Cell Atlas strain. Accordingly, genes filtered out based on these data are likely to have genuinely low expression in the corresponding tissue, rather than low expression driven by TEs in the w¹¹¹⁸ strain. This filtered gene set was used in downstream analyses to provide a more robust assessment of TE effects on nearby gene expression.

For each tissue, we found that the distributions of mean gene expression between TE-adjacent and background genes broadly overlapped (example tissue in **Figure 1A**, and the rest of the tissues in **Figure S2**), and TE-adjacent genes did not show significantly reduced expression relative to background genes (*Mann-Whitney U test, p* > 0.05; **Figure 1B**). This lack of significance is unlikely to be a result of low statistical power, given that we have, for a tissue, on average 733 TE-adjacent genes (range 599-883 genes) and 4,514 background genes (range 3,621-5,564 genes) that have sufficiently high expression levels to conduct the analysis (**Table S1**). We also tested whether intergenic TEs have an impact on the mean expression of nearby genes by conducting correlation analysis between mean gene expression and distance to the nearest TE, but found no significance across tissues except for a weak negative correlation in the ovary (*Spearman correlation test, ρ* = −0.0789, *p* = 0.0445; **Table S2**). Importantly, to ensure that the lack of impact of TEs on adjacent gene expression was not an artifact of TE-adjacent genes being preferentially removed by the above filtering procedure, we tested whether genes excluded for low expression were overrepresented among TE-adjacent genes and found no significance for 10 out of 13 tissues (**Figure S3**). Furthermore, TE-adjacent genes were significantly underrepresented among excluded genes in the head and heart (*p* < 0.05, **Figure S3**), which would make our observations conservative, whereas there is a modest enrichment of TE-adjacent genes being filtered for low expression in the ovary (odds Ratio = 1.133, *Fisher’s Exact test, p* = 0.0137). Overall, our observations suggest a lack of detectable impacts of intergenic TEs on the mean expression of adjacent genes.

**Figure 1.**
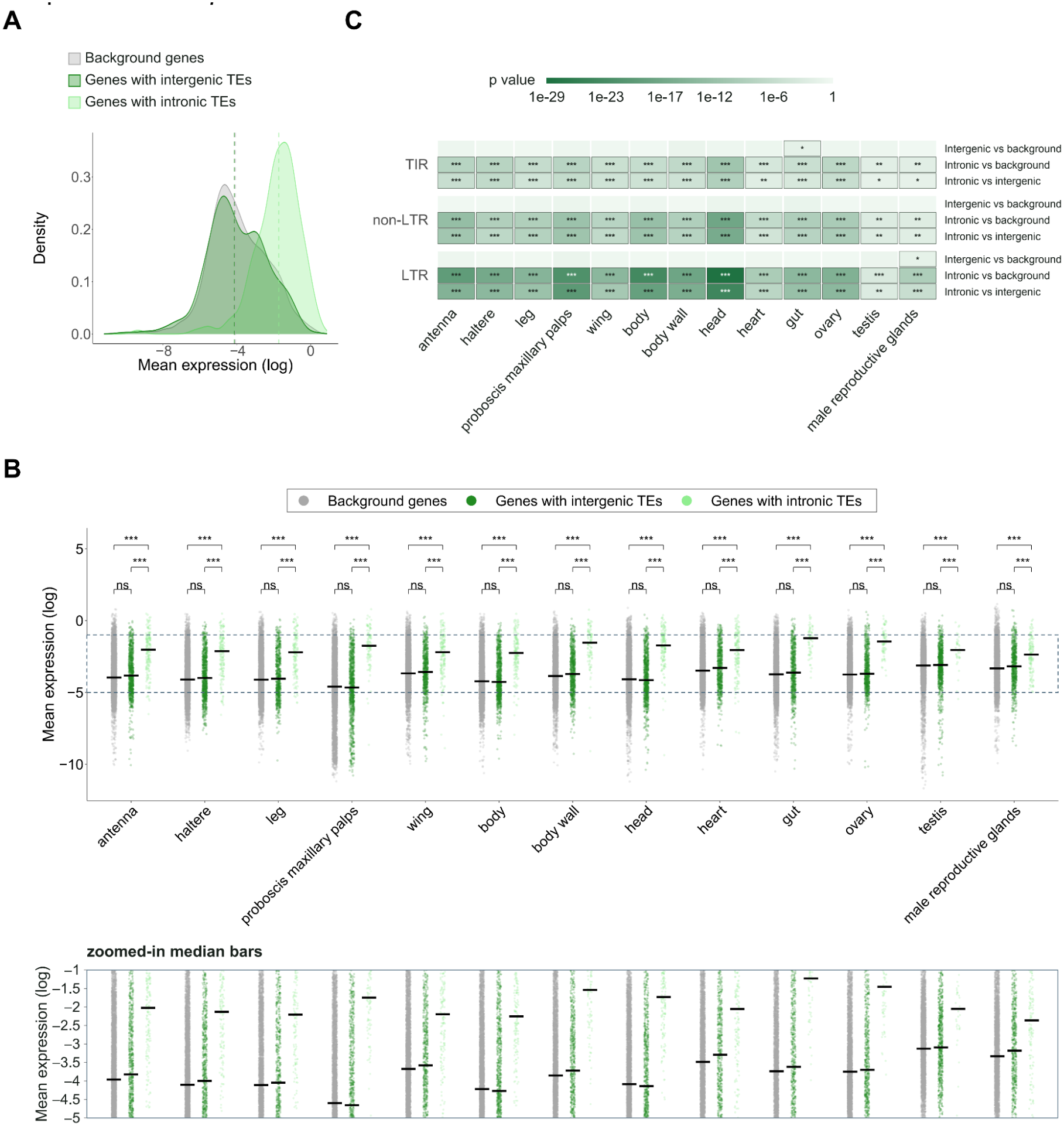
Intergenic TEs have no consistent effect on the mean expression of adjacent genes across tissues. (A) Density distributions of log-transformed mean expression in a representative tissue (head) for background genes (gray), genes adjacent to intergenic TEs (dark green), and genes harboring intronic TEs (light green). Dashed vertical lines indicate group medians. (B) Distributions of log-transformed mean expression across 13 tissues for the same three groups. Points represent individual genes (jittered), and black crossbars indicate group medians. Brackets indicate pairwise comparisons within each tissue using *Mann–Whitney U tests (*ns, not significant, *, *p* < 0.05, **, *p* < 0.01, ***, *p* < 0.001). (C) Heatmap of pairwise comparisons of mean expression among background genes, genes adjacent to intergenic TEs, and genes harboring intronic TEs (intergenic vs. background, intronic vs. background, and intronic vs. intergenic) across 13 tissues, shown separately for TIR, non-LTR, and LTR TEs. Darker shading indicates smaller *p*-values from *Mann–Whitney U tests*. Black outlines mark comparisons with *p* < 0.05.

Previous studies have repeatedly found that RNA-based TEs, particularly LTR TEs, exhibit more extensive spreading of repressive marks into adjacent sequences in *D. melanogaster* (Lee 2015; Lee and Karpen 2017; Huang et al. 2022). If TEs’ epigenetic effects reduced the mean expression of adjacent genes, this effect should therefore be most detectable for genes near LTR TEs. Nevertheless, we again found no consistent reduction in the mean expression of genes adjacent to any order of intergenic TEs compared with background genes, with only two exceptions: genes near TIR TEs in the gut (*p* = 0.0229) and genes near LTR TEs in the male reproductive glands (*p* = 0.0372; **Figure 1C**). Overall, our observations echo a large body of literature showing that TE-associated enrichment of repressive marks does not consistently reduce mean gene expression (reviewed in Choi and Lee 2020 and Kelleher et al. 2020; Rezvykh et al. 2026).

### Intergenic TEs are associated with increased expression noise of adjacent genes across tissues

The spreading of repressive marks from constitutive heterochromatin into adjacent genes is widely observed to increase between-cell differences in expression (Gowen and Gay 1934; Elgin and Reuter 2013). If the spreading of repressive marks from silenced euchromatic TEs has a similar effect, genes located near TEs should exhibit higher expression noise than genes far from TEs. To test this prediction, we compared the distributions of expression noise between TE-adjacent and background genes across the 13 adult tissues.

Gene expression noise inherently depends on mean expression (Raj and van Oudenaarden 2008; Eling et al. 2019), and several metrics have been developed to remove this mean dependency when quantifying gene expression variability (Brennecke et al. 2013; Eling et al. 2018; reviewed in Eling et al. 2019). We chose to use the Fano factor, defined as σ²/μ, where σ² and μ are the variance and mean of a gene’s expression. Previous studies have suggested that, compared with alternative measures such as raw variance or the coefficient of variation (CV; σ/μ, where σ is the standard deviation), the Fano factor is less biased by mean–variance coupling and is widely used to characterize transcriptional noise in both bulk and single-cell datasets (Eling et al. 2019; Chen et al. 2026). Consistently, we found CV exhibited a strong dependence on mean expression, with lowly expressed genes showing disproportionately high variability, whereas the Fano factor substantially reduced this dependence (**Figure S4**). Importantly, because TEs were generally not associated with altered mean expression of adjacent genes (**Figure 1**), any residual dependence of expression noise on mean expression should not systematically bias our comparison between TE-adjacent and background genes.

Compared to the distributions of expression noise of background genes, we found a general shift toward higher expression noise in TE-adjacent genes (**Figure 2A and Figure S5; Table S 3**). This TE-associated increase in expression noise was statistically significant in eight of the 13 tissues (*Mann-Whitney U test*, **Figure 2B**), with particularly strong signals in body parts (four of five tissues: body, body wall, gut, and head). Among these tissues, the largest increase was in the testis, where the median expression noise of TE-adjacent genes was 2.76% higher than that of background genes. Notably, this TE-associated increase in expression noise was greater for genes with upstream than with downstream intergenic TEs in most tissues. Only genes with upstream TEs showed a significant increase in seven tissues, and expression noise differed significantly between genes with upstream and downstream TEs in one additional tissue (**Figure S6**). We also investigated whether the TE-associated increase in expression noise depends on the proximity and number of nearby TEs. Among genes with at least one TE within 20 kb, expression noise was generally negatively associated with distance to the nearest TE (**Figure S7**) and generally positively associated with the presence of more than one TE within 20 kb (**Figure S8**), yet only the association between expression noise and distance to the nearest TE in the proboscis and maxillary palps was significant (*Spearman correlation test*, *p* = 0.0229). In addition, while genes adjacent to TIR TEs showed no significant difference in expression noise relative to background genes except in wing (**Figure 2C**), genes near RNA-based TEs showed significantly increased expression noise across a broad range of tissues: seven for non-LTR TEs (three appendages tissue, three body parts, and one gonad) and six for LTR TEs (two appendage tissues, three body parts, and one gonad; **Figure 2C**; *Mann–Whitney U tests*, *p* < 0.05).

**Figure 2.**
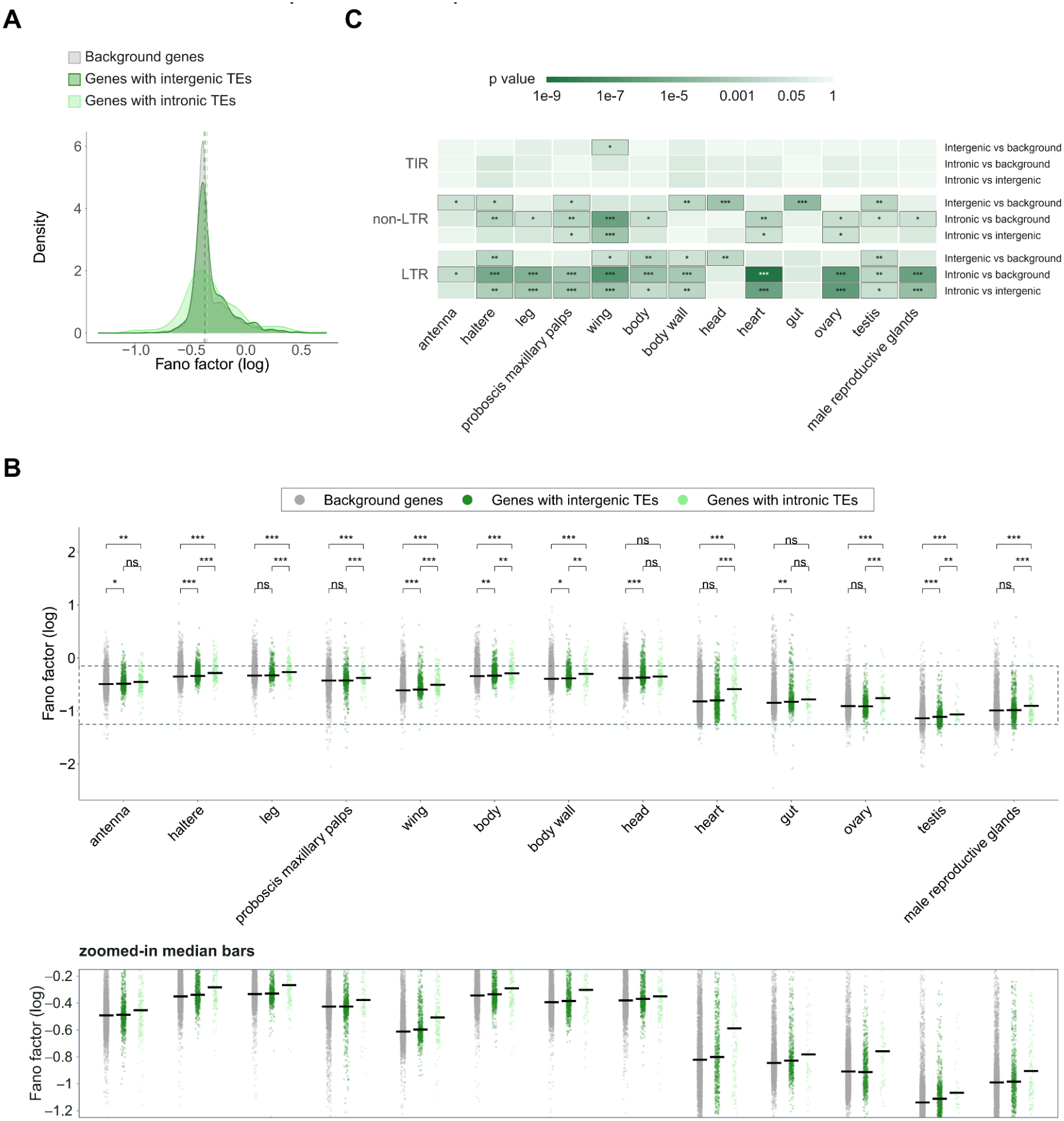
Intergenic TEs are associated with higher expression noise of adjacent genes across tissues. (A) Density distributions of log-transformed expression noise in a representative tissue (head) for background genes (gray), genes adjacent to intergenic TEs (dark green), and genes harboring intronic TEs (light green). Dashed vertical lines indicate group medians. (B) Distributions of log-transformed expression noise across 13 tissues for the same three groups. Points represent individual genes (jittered), and black crossbars indicate group medians. Brackets above each tissue indicate the significance of differences between groups based on the *Mann-Whitney U test* (ns, not significant, *, *p* < 0.05, **, *p* < 0.01, ***, *p* < 0.001). (C) Heatmap of pairwise comparisons of expression noise among background genes, genes adjacent to intergenic TEs, and genes harboring intronic TEs (intergenic vs. background, intronic vs. background, and intronic vs. intergenic) across 13 tissues, shown separately for TIR, non-LTR, and LTR TEs. Darker shading indicates smaller *p*-values from *Mann–Whitney U tests*. Black outlines mark comparisons with *p* < 0.05.

Several gene features are known to contribute to higher expression noise. Promoter architecture, particularly the presence of a TATA box, is one of the strongest known predictors of high expression noise (Raser and O’Shea 2004; Field et al. 2008). The density of regulatory sequences has also been positively associated with expression noise (Sharon et al. 2014). In addition, cell-type-specific genes are expected to show higher expression noise when estimated from single-cell transcriptomic data (Dueck et al. 2015). To ensure that the observed difference in expression noise (**Figure 2**) was not driven by such intrinsic gene properties, we examined whether these features differ between TE-adjacent and background genes. TE-adjacent and background genes did not differ significantly in the frequency of predicted promoter TATA-box motifs in any tissue except the gut (8.01% vs. 5.84%; *Fisher’s exact test, p* = 0.043; **Figure S9**). TE-adjacent genes were also not located in regions of higher local gene density, a proxy for the local density of regulatory sequences. Instead, TE-adjacent genes had slightly fewer neighboring genes than background genes (median of 8 vs. 9 genes within ±20 kb; *Mann–Whitney U test, p* = 8.70 × 10⁻²³; **Figure S10**), which, if anything, would predict lower rather than higher expression noise. TE-adjacent genes showed slightly greater cell-type specificity than background genes in only three out of the eight tissues where TEs are associated with higher expression noise (haltere, wing, and head; *Mann–Whitney U test, p* < 0.05; **Figure S11**). Because the TE-associated increase in expression noise was also observed in the remaining five tissues, where cell-type specificity did not differ, differences in cell-type specificity between TE-adjacent and background genes are unlikely to explain this increase. Together, these analyses suggest that the TE-associated increase in expression noise is unlikely to be explained by TEs preferentially residing near genes with intrinsically higher expression noise. Overall, we found that TEs, especially RNA-based TEs, were associated with increased expression noise of adjacent genes, consistent with this increase being driven by TEs’ epigenetic effects.

### TE-associated increase in expression noise is also observed at the cell-type level

Our tissue-level analyses, which averaged across all cell types within a tissue, found that intergenic TEs had no consistent effect on the mean expression of adjacent genes but were significantly associated with increased expression noise. Given that chromatin environments (Henry et al. 2012) and TE regulation (Malone et al. 2009; Story et al. 2019) vary among cell types, we also investigated whether intergenic TEs are associated with consistent or variable changes in the mean expression and/or expression noise of adjacent genes across cell types using the large number of annotated cell types of the Fly Cell Atlas.

For each cell type, we compared the mean expression between TE-adjacent and background genes using *Mann-Whitney U tests*. The difference is significant in 16 of 319 cell types (5.02%; **Figure 3A, Table S4**), with TE-adjacent genes having lower expression in six cell types and higher expression in ten (*Mann-Whitney U test, p <* 0.05). The proportion of cell types with a significant difference in either direction did not exceed that expected by chance (*Fisher’s Exact test, p =* 0.50). Cell types with TE-adjacent genes showing significantly lower mean expression were predominantly germline-related cells (especially spermatocytes), whereas those with increased mean expression were observed across both germline-related and somatic cell types (**Table S4**). To obtain a broader view of TE-associated effects on gene expression, we also calculated, for each cell type, the relative change in the median of mean expression between TE-adjacent and background genes (see Materials and Methods), and tested whether the distribution of these relative changes across cell types within each tissue was shifted from zero. The relative change in the median of mean expression differed in direction among tissues and, intriguingly, was significantly shifted *above zero* in eight tissues (**Figure S12**), indicating that TE-adjacent genes tend to have higher mean expression than background genes in most cell types within these tissues.

**Figure 3.**
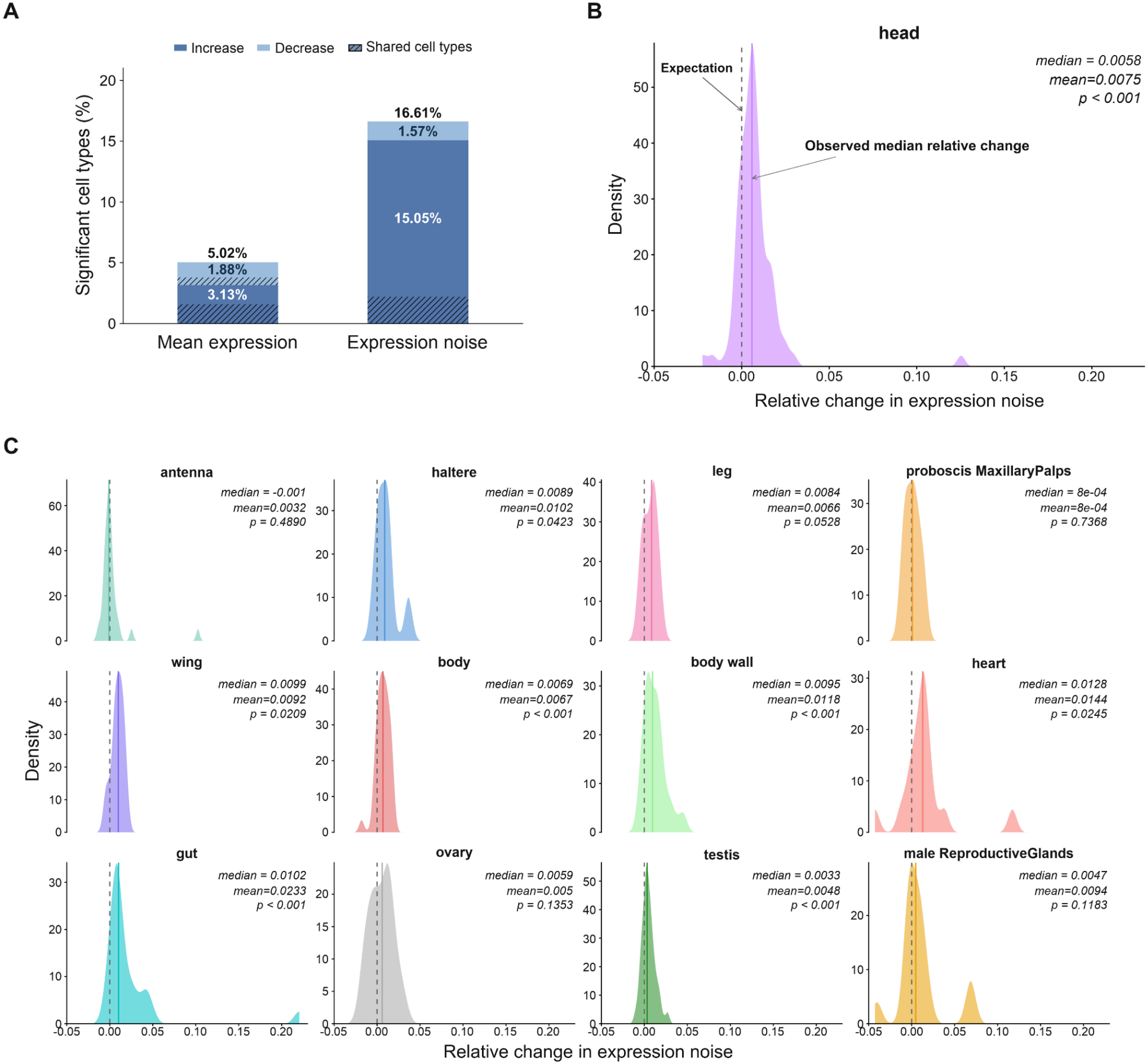
Intergenic TEs are associated with increased expression noise across cell types. **(A)** Percentage of the 319 tissue-cell type pairs showing significant changes in mean expression (16/319, 5.0%) or expression noise (53/319, 16.6%) in intergenic TE-adjacent genes relative to background genes (*Mann–Whitney U test*, *p* < 0.05). Hatched portions indicate the seven tissue-cell type pairs shared between mean expression and expression noise. **(B)** Distribution of relative changes in expression noise across cell types in a representative tissue (head). **(C)** Corresponding distributions for the remaining 12 tissues. For each cell type, the relative change was calculated as (median Fano factor of genes adjacent to intergenic TEs – median Fano factor of background genes) / median Fano factor of background genes. Dashed gray lines indicate zero change, and solid colored lines indicate observed tissue medians. Each panel reports the median, the mean, and the *p-value* from a one-sample *Wilcoxon* signed-rank test against zero.

In contrast to the lack of a consistent effect of TEs on the mean expression of adjacent genes across cell types, 48 of 319 cell types (15.05%) showed significantly increased expression noise in TE-adjacent genes relative to background genes (**Figure 3A; Table S5**), which is significantly more than expected by chance (odds ratio = 3.35; *Fisher’s exact test, p* = 1.59 × 10⁻⁵). These cell types were diverse in origin, including neural cells (particularly glia), germline cells, fat body, hemocytes, non-neuronal components of the eye (cone and pigment cells), and epithelial cells of multiple tissues (**Table S5**). Among these cell types, the largest relative increase in expression noise was in adult fat body cells in the gut (22.05%), followed by the salivary gland (heart dataset; 11.72%), fat body (accessory gland dataset; 6.98%), and gut epithelial cell types (enterocytes of the anterior adult midgut epithelium, 4.15%; midgut large flat cells, 4.02%). The relative change in expression noise across cell types within each tissue was also remarkably consistent: in all tissues except the antenna, the distribution shifted toward higher expression noise in TE-adjacent genes than background genes, whereas the antenna showed no bias in either direction (**Figure 3B, C**). Despite the small number of cell types per tissue (8-81; median 20), and thus likely limited statistical power, this shift was statistically significant in 8 of 13 tissues (haltere, wing, body, body wall, gut, head, heart, and testis; **Figure 3B, C**). Overall, these cell-type-level analyses recapitulated our tissue-level results that TEs have no consistent effect on mean gene expression but are broadly associated with increased expression noise of adjacent genes, suggesting that this effect is general rather than restricted to a small subset of cell types or tissues.

### Intronic TEs are also associated with increased expression noise of affected genes

While our analyses above focused on intergenic TEs, an appreciable fraction of euchromatic TEs (328 of 643; 51.01%) in the strain used by the Fly Cell Atlas are located within introns (**Figure S1B**). Intronic TEs may affect host gene expression differently from intergenic TEs, such as acting as regulatory sequences affecting transcription (van’t Hof et al. 2016) or splicing (Ong-Abdullah et al. 2015). We therefore compared the mean and variability of expression of genes harboring intronic TEs with those of genes near intergenic TEs and background genes.

Genes harboring intronic TEs showed significantly higher mean expression than both genes near intergenic TEs and background genes in all tissues (*Mann–Whitney U tests, p* < 0.05 for all comparisons; **Figure 1B; Table S1**), and this increase is observed across all three major TE orders (**Figure 1C**). This observation contrasts with multiple previous studies that found intronic TEs to be generally associated with reduced gene expression (Cridland et al. 2015; Uzunović et al. 2019; Rezvykh et al. 2026). One possible explanation for this discrepancy is technical. Specifically, in single-nucleus RNA-seq data, which capture both mature and pre-mRNA, genes with longer spans tend to show an upward bias in estimated mean expression (Chamberlin et al. 2024; Kuo et al. 2024; see Materials and Methods). Consistent with this possibility, genes harboring intronic TEs were longer than background genes (**Figure S13**), likely because longer introns provide larger targets for TE insertion, and longer genes had higher mean expression in our data (**Figure S14**). Regression analyses jointly considering gene length (or total intron length) and intronic TE status still found significantly higher mean expression for genes harboring intronic TEs in five tissues (**Table S6**). Nevertheless, given the contrast with previous findings, we interpret this result with caution.

Genes with intronic TEs also showed significantly higher expression noise than genes adjacent to intergenic TEs and background genes in 10 and 11 of the 13 tissues, respectively (*Mann–Whitney U tests,* p < 0.05; **Figure 2B; Table S3**). Unlike the increase in mean expression, this difference is unlikely to be explained by gene length, because the association between gene length and expression noise varied in direction across tissues (**Figure S15**). Notably, gene length was negatively correlated with expression noise in eight of the 13 tissues. Because genes harboring intronic TEs are longer, this would, if anything, bias against the observed increase in noise associated with intronic TEs. By looking at TEs of different order, we found the increase in expression noise of genes with intronic TEs significant in most tissues for non-LTR TEs (9 of 13) and LTR TEs (11 of 13), but none for TIR TEs (Figure 2C). Given that RNA-based TEs show stronger spreading of repressive marks into flanking regions (Lee and Karpen 2017; Huang et al. 2022), this observation is consistent with the epigenetic effects of intronic TEs increasing the expression noise of their host genes.

### Intergenic TEs that are evolutionarily young are associated with higher expression noise of adjacent genes

Given previous studies showing selection against increased expression noise (Metzger et al. 2015, Duveau et al. 2018), we investigated whether TE-associated increases in expression noise of adjacent genes may similarly be subject to purifying selection. Genetic variants under purifying selection are expected to have shorter sojourn times in a population (Williamson and Orive 2002). Consequently, genetic variants, including TE insertions, that are strongly selected against tend to be removed from populations quickly, so those that remain are typically evolutionarily young. TE age has therefore been used as a proxy for the strength of selection against TE insertions (reviewed in Barrón et al. 2014). We inferred the relative age of intergenic TEs based on the principle that each TE copy begins accumulating mutations after inserting into a new genomic location and younger copies should retain greater sequence similarity to other copies of the same family (Lerat et al. 2003; Bergman and Bensasson 2007). Using highly contiguous genome assemblies from *D. melanogaster* strains that cover the global genetic diversity of the species (Chakraborty et al. 2019), we applied Pannagram (Igolkina et al. 2025) to construct a sequence-similarity graph among TE insertions (see Materials and Methods; **Figure S16**). TEs with high sequence similarity to many other copies (hub size ≥ 200) were classified as evolutionarily young.

We observed a consistent and apparent trend of higher expression noise in genes adjacent to young TEs than in genes adjacent to other intergenic TEs in all tissues except the ovary (**Figure 4**), with the largest increases in the heart (12.71%), body wall (4.52%), and haltere (3.70%). This difference was statistically significant in six tissues (antenna, haltere, wing, whole body, body wall, and heart; *Mann–Whitney U tests*, *p* < 0.05; **Figure 4; Table S7**). Furthermore, compared with background genes, genes near young TEs showed significantly higher expression noise in 10 of 13 tissues, whereas genes near other intergenic TEs did so in only six, generally with weaker significance (**Figure 4; Table S7**). Analyses using other hub-size thresholds yielded largely consistent results (**Table S7**), indicating that the association between young TEs and greater increases in the expression noise of adjacent genes is robust to the choice of threshold.

**Figure 4.**
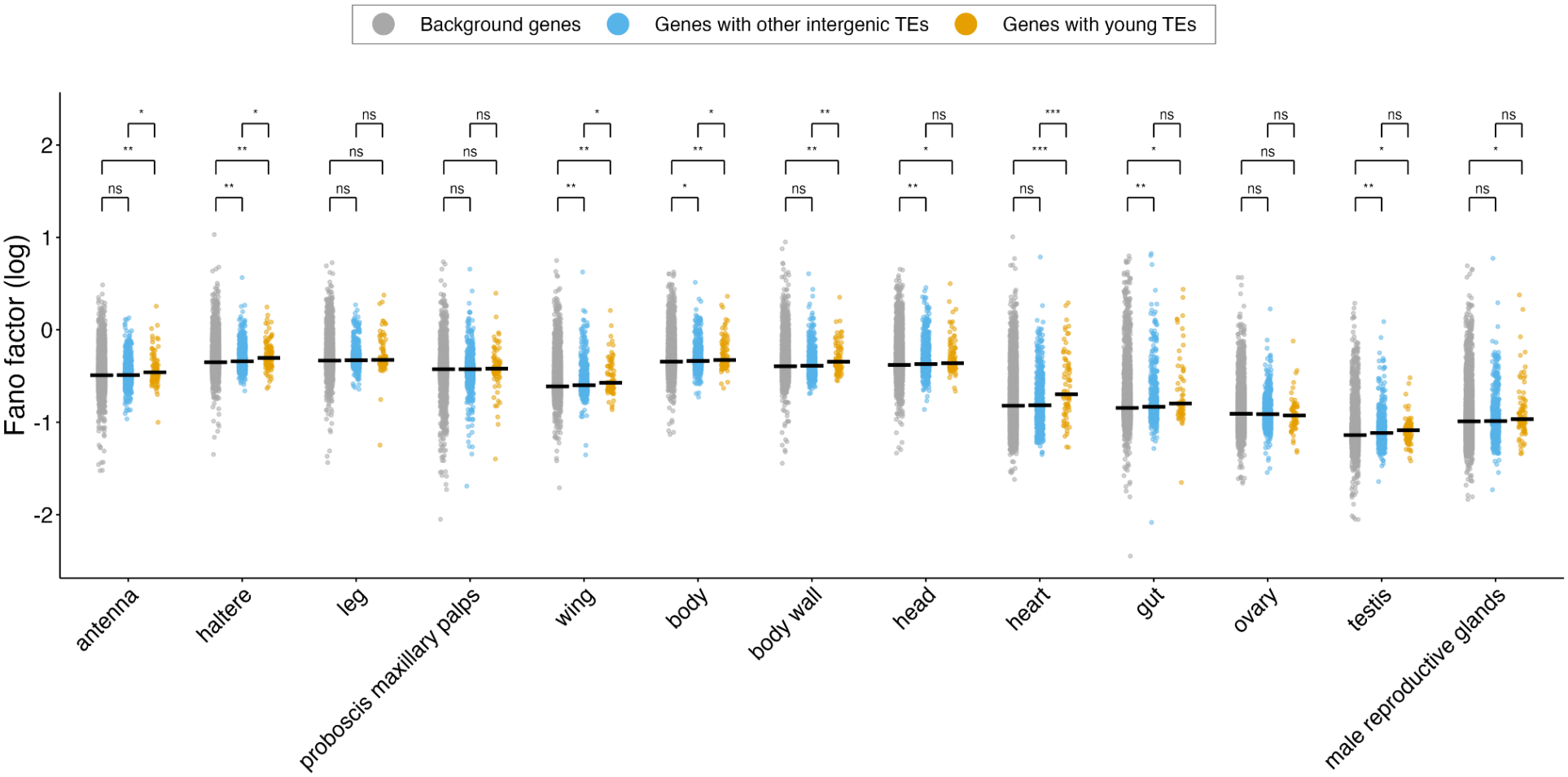
Genes adjacent to young intergenic TEs show greater increases in expression noise than genes adjacent to other intergenic TEs. Log-transformed Fano factors are shown for background genes (gray), genes adjacent to other intergenic TEs (blue), and genes adjacent to young intergenic TEs (orange). Each jittered point represents one gene, and black horizontal bars indicate group medians. Brackets show pairwise comparisons using *Mann–Whitney U tests* (ns, not significant, *, *p* < 0.05, **, *p* < 0.01, ***, *p* < 0.001).

TE order was observed to correlate not only with TEs’ epigenetic effect (Lee and Karpen 2017; Huang et al. 2022), but also with TE age (Bergman and Bensasson 2007), and our above analysis also found that this factor correlates with TE-associated increase in expression noise of adjacent genes (**Figure 2C**). To ensure our observed higher expression noise associated with young genes is not driven by young TEs tending to be of a particular order, we conducted regression analyses that jointly considered these factors, and found that young TEs remained positively and significantly associated with expression noise of adjacent genes in eight of 13 tissues (*Multiple linear regression, p* < 0.05; **Table S8**). Overall, our observations reveal that evolutionarily young TEs tend to associate with higher expression noise in adjacent genes, likely through their epigenetic effects, which is consistent with stronger purifying selection against them.

### Variation in chromatin environment may underlie between-tissue differences in TE-associated effect on expression noise

We next investigated what might contribute to the varying strength of the association between intergenic TEs and increased expression noise of adjacent genes across tissues. Previous studies have found that variation in the chromatin environment, modulated by genes that regulate heterochromatin, is associated with variation in the spreading of repressive marks from TEs into flanking sequences (Lee and Karpen 2017; Huang et al. 2022). If this spreading underlies the TE-associated increase in expression noise, tissues showing significant TE effects on expression noise should differ in their expression of genes known to modulate heterochromatin. To test this prediction, we used a previously published list of genes known or suggested to modulate heterochromatin (Lin et al. 2024), which includes three categories: (1) suppressors and enhancers of variegation [*Su(var)s* and *E(var)s*], identified as genetic modifiers of position-effect variegation whose mutations suppress or enhance heterochromatin-mediated silencing, respectively (Girton and Johansen 2008; Elgin and Reuter 2013); (2) heterochromatin proteins that colocalize with the chromocenter; and (3) histone-modifying enzymes that promote or inhibit the enrichment of H3K9me2/3 at heterochromatin. For each gene, we calculated a z-score comparing its expression between tissues with and without a significant TE-associated increase in expression noise, and then compared the distribution of z-scores for heterochromatin-related genes with that of all other genes in the genome (**Figure 5**). A positive z-score indicates higher expression of the focal gene in tissues where intergenic TEs are associated with elevated expression noise. The distributions of z-scores for *Su(var)s* and heterochromatin proteins were shifted toward higher values relative to other genes (*Kolmogorov–Smirnov tests, p* = 0.033 and 0.046, respectively). When pooled, genes that promote heterochromatin (*Su(var)s*, heterochromatin proteins, and H3K9me2/3-promoting enzymes) differed significantly from other genes (*Kolmogorov–Smirnov tests, p* = 0.011), whereas genes that weaken heterochromatin (E(var)s and H3K9me2/3-inhibiting enzymes) did not (*Kolmogorov–Smirnov tests, p* = 0.42). These results suggest that higher expression of heterochromatin-promoting genes may contribute to variation among tissues in the TE-associated increase in expression noise.

**Figure 5.**
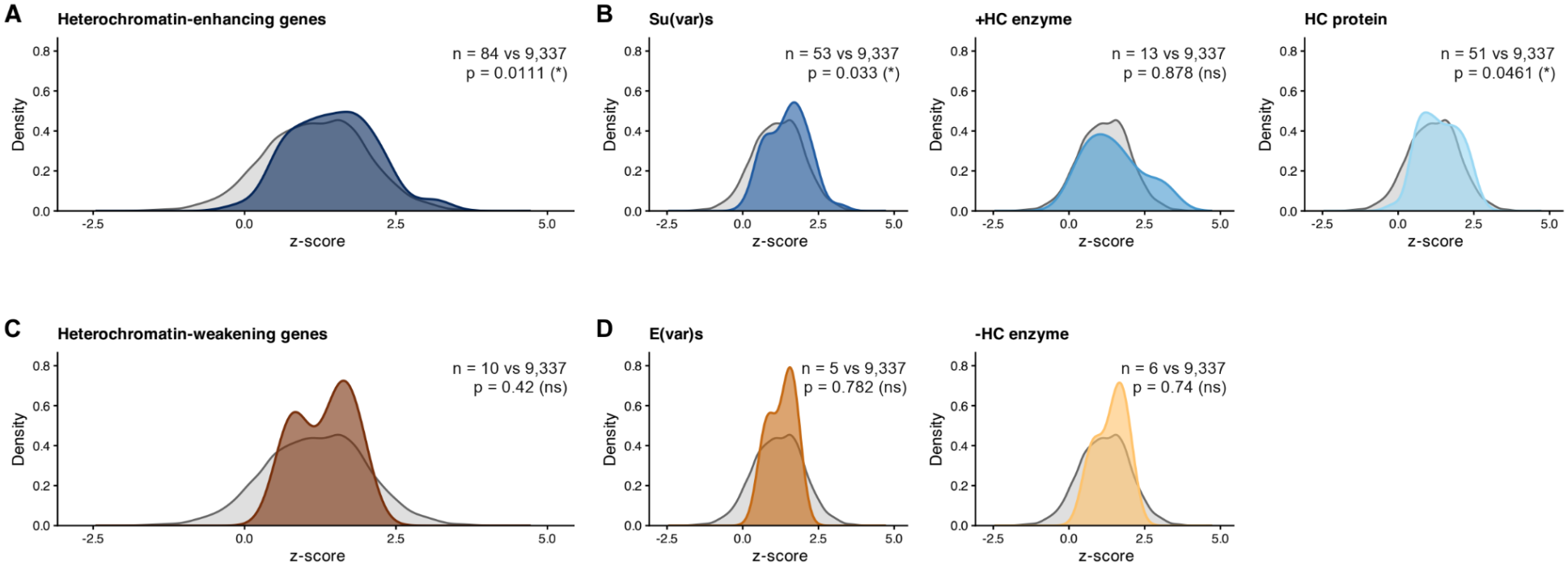
Heterochromatin-promoting genes have higher expression in tissues with a TE-associated increase in expression noise. Density plots show gene-level *z*-scores for **(A)** all heterochromatin-enhancing genes and **(B)** separately for *Su(var)s*, heterochromatin-promoting enzymes (+HC), and heterochromatin proteins, **(C)** all heterochromatin-weakening genes and **(D)** separately for *E(var)s* and heterochromatin-reducing enzymes (−HC). Positive *z*-scores indicate higher mean expression ranks in tissues with a significant TE-associated increase in expression noise than in other tissues. Colored curves show the selected gene sets, and gray curves show the 9,337 control genes remaining after exclusion of all selected genes. Each plot reports the gene counts and the *p*-value from a *Kolmogorov–Smirnov* test (ns, not significant, *, *p* < 0.05, **, *p* < 0.01, ***, *p* < 0.001).

## Discussion

Epigenetic silencing mediated through the enrichment of repressive marks is a common mechanism by which eukaryotic hosts suppress the selfish replication of TEs (reviewed in Slotkin and Martienssen 2007; Choi and Lee 2020). The establishment and maintenance of these repressive marks often involve self-reinforcing loop, in which the repressive marks are recognized by reader proteins that further recruit enzymes responsible for depositing the same repressive marks on neighboring nucleosomes (Elgin and Reuter 2013). As a result, the spreading of repressive marks from silenced euchromatic TEs may be an unavoidable consequence of TE epigenetic silencing. TE-mediated spreading of repressive marks has been widely observed across taxa (reviewed in Choi and Lee 2020) and is inferred to be selected against (Lee 2015; Lee and Karpen 2017; Huang et al. 2022). Yet, how it impairs host fitness remains unclear (reviewed in Choi and Lee 2020; Kelleher et al. 2020). In particular, despite the expectation that repressive marks should be associated with suppressed gene expression (reviewed in Pikaard and Mittelsten Scheid 2014; Allis and Jenuwein 2016), TE-mediated spreading of these marks into adjacent genes does not consistently reduce their expression (Quadrana et al. 2016; Stuart et al. 2016; Lee and Karpen 2017; Choi and Purugganan 2018; Huang et al. 2022; Coronado-Zamora and González 2025; Rezvykh et al. 2026). Motivated by this puzzling observation, we used Fly Cell Atlas data (Li et al. 2022) to investigate the association between intergenic TEs and the expression of adjacent genes across 13 adult *Drosophila* tissues and 319 cell types. Consistent with previous studies, we found limited evidence that TEs are associated with reduced expression of adjacent genes (**Figure 1**). In contrast, across multiple tissues and in more cell types than expected by chance, genes near intergenic TEs are found to have higher expression noise (**Figure 2**), which is an often-overlooked aspect of gene expression that has been shown to be under selection (Metzger et al. 2015; Duveau et al. 2018). Our observations point to a previously unrecognized mechanism by which TEs may reduce host fitness, specifically by increasing the expression noise of adjacent genes.

Intergenic TEs could increase the expression noise of adjacent genes through several mechanisms. First, the spreading of repressive marks from constitutive heterochromatin into nearby genes is stochastic, producing variable epigenetic states across cells (Elgin and Reuter 2013). Importantly, this variability arises not merely from the loss of silencing established early in development, but also from repeated switching between silenced and active states in individual cells throughout development (Bughio et al. 2019), which could increase expression variability without necessarily altering mean expression. TE-mediated spreading of repressive marks could behave similarly and thereby increase the expression noise of adjacent genes. More generally, expression noise depends on local chromatin context (Chen and Zhang 2016; Meeussen and Lenstra 2024; Hong et al. 2024), and perturbing such context could increase expression noise (Bintu et al. 2016; Wu et al. 2017). In particular, “conflicting” chromatin states, most notably repressive marks near active transcription start sites, are associated with elevated expression noise (Faure et al. 2017). Consistent with this possibility, intergenic TEs located upstream of genes, and thus closer to their promoters, were more strongly associated with increased expression noise than those located downstream (**Figure S6**). Alternatively, independent of their epigenetic effects, TEs could alter expression noise by disrupting enhancers, which influence expression variability by modulating transcriptional burst *frequency* (Fukaya et al. 2016; Larsson et al. 2019) or by buffering transcriptional noise (e.g., by shadow enhancers, (Waymack et al. 2020)). However, we quantified noise using the Fano factor, which theory predicts depends primarily on the size, rather than the frequency, of transcriptional bursts (Shahrezaei and Swain 2008). Accordingly, our results may be more likely driven by TE-induced changes in local chromatin state than by disruption of enhancers.

Our observations generally favor the interpretation that TE-mediated spreading of repressive marks generates cell-to-cell variability in the epigenetic states of adjacent genes and thereby increases their expression noise. Specifically, TE-associated effects on increased expression noise were strongest for RNA-based TEs, which cause more extensive spreading of repressive marks (Lee and Karpen 2017; Huang et al. 2022), and for TEs located upstream of genes and thus closer to their promoters (see above discussion). Because we analyzed a single *D. melanogaster* strain, an alternative explanation of our observation is that TEs are preferentially inserted, or retained, near genes with intrinsically high expression noise. For example, noise is inversely related to gene essentiality (Fraser et al. 2004; Newman et al. 2006), and TE insertions near non-essential genes are less likely to be deleterious and thus to be removed from populations. However, TE-adjacent and background genes did not differ in their essentiality (**Figure S17**) nor in several gene properties known to influence noise (**Figure S9-S11)**. Moreover, evolutionarily young TEs were associated with greater increases in the expression noise of adjacent genes, which is difficult to explain by retention bias alone. Future studies that profile both the epigenetic state and the expression of TE-adjacent genes in the same cells, for example by single-cell multi-omic analyses (Zhu et al. 2021) or by combining RNA FISH with immuno-FISH, would provide a direct test of the causal role of TE-mediated spreading of repressive marks. Applying such approaches to *Drosophila* strains with distinct TE insertion profiles (Rech et al. 2022), building on previous inference approaches (Lee and Karpen 2017; Huang et al. 2022), could further confirm that the TE-associated increase in expression noise reflects the epigenetic effects of TEs rather than insertion or retention biases.

While the TE-associated increase in expression noise of adjacent genes was observed broadly, it was not universal across tissues and cell types. Comparisons among *Drosophila* species have found that variation in the expression of heterochromatin regulators is associated with variation in the strength of TE-mediated spreading of repressive marks (Huang et al. 2022). Our results extend this association to tissue levels, finding that genes whose protein products promote heterochromatin function were generally more highly expressed in tissues showing a significant TE-associated increase in expression noise (**Figure 5**). Repressive epigenetic states depend on both their establishment early in development and their maintenance throughout development, processes that could rely on distinct sets of regulators (Gu and Elgin 2013; Bughio and Maggert 2022). Because we analyzed adult tissues, the elevated expression of these regulators may primarily reflect their role in maintaining heterochromatin, although differences in their expression during establishment could also contribute. Furthermore, heterochromatin regulators differ in how they affect the rates of switching between silenced and active states (Bintu et al. 2016), so variation in their expression could also shape the expression noise of the TE-adjacent gene through such a direct mechanism.

Our analysis found that young TEs, which are expected to be more strongly selected against, were generally associated with greater increases in the expression noise of adjacent genes than other intergenic TEs. This effect was particularly pronounced in several appendage tissues (antenna, haltere, and wing; **Figure 4**), which did not necessarily show the strongest overall TE-associated increase in expression noise (**Figure 2**). While differences in the number of expressed genes, and thus statistical power, among tissues may contribute to this pattern, such an observation raises the possibility that TE-induced noise may be most costly in tissues whose functions directly affect survival (e.g., halteres for flight stabilization) and reproduction (e.g., wings for courtship song). Nevertheless, it remains unclear whether such increases in expression noise are costly enough to shape the evolution of host genomes and TEs. In yeast, a two-fold increase in expression noise reduces fitness nearly as much as a two-fold change in mean expression, by about 1% on average (Schmiedel et al. 2019). In comparison, the TE-associated increases in expression noise we observed reached up to ∼3% at the tissue level, where estimates are averaged across cell types, up to 22% in specific cell types, and up to ∼41% for genes adjacent to young TEs. Although fitness costs of expression noise estimated in yeast cannot be directly translated to flies, even very small fitness effects can be efficiently selected against in species with large effective population sizes, such as *D. melanogaster* (∼10⁶; Li and Stephan 2006; Sheehan and Song 2016). Our estimates therefore suggest selection against TE-induced expression noise could play an important role in shaping the evolutionary dynamics of TEs.

Importantly, although we measured expression noise among cells within tissues and thus within individuals, such noise can also generate phenotypic differences among genetically identical individuals (Raj et al. 2010, reviewed in Symmons and Raj 2016). A TE insertion could thus both reduce mean fitness (through increased expression noise within an individual) and increase the variance in fitness among individuals carrying it. Population genetic theories have suggested that such increased variance in reproductive success could impose an additional fitness cost that facilitates purging of the deleterious variants (Gillespie 1974) or reduce the efficacy of selection against expression noise, a similar effect to a reduction in population size (Wang and Zhang 2011). Future population genetic modeling will be needed to evaluate how selection against these previously overlooked deleterious effects of TEs, mediated through an increase in expression noise of adjacent genes, may shape the evolutionary dynamics of TEs.

## Materials and methods

### Generation of chromosomal-level genome assembly for *w^1118^* strain

High molecular weight (HMW) DNA was isolated from ∼150 pooled male flies of the *w*¹¹¹⁸ strain that was used to generate the single-nucleus RNA-seq data of 13 adult tissues (Li et al. 2022), following the protocol described by Chakraborty et al. (2016). The HMW DNA was sheared using a Covaris g-TUBE and used to construct barcoded libraries with the SMRTbell Express Template Prep Kit 2.0 (Pacific Biosciences) according to the manufacturer’s guidelines. Following a final size-selection step, the barcoded libraries were multiplexed and sequenced on a Pacific Biosciences Sequel II platform at the UC Irvine Genomics High-Throughput Facility.

The sequencing run yielded PacBio HiFi reads with a mean read length of 13,788 bp and an average genome coverage of 24×. Adapters were removed, and reads shorter than 6 kb were filtered out using Cutadapt v4.0 with the parameter -m 6000 (Martin 2011). The retained reads were assembled with hifiasm v0.24.0-r702 (Cheng et al. 2021) using default parameters. To remove potential contaminant sequences, the resulting contigs were screened with GenomeFLTR (https://genomefltr.tau.ac.il; Dotan et al. 2023) against the Kraken standard database, which includes complete bacterial, archaeal, and viral genomes from RefSeq, and contigs identified as contaminants were removed. To generate a chromosome-level assembly, we used RagTag v2.1.0 (Alonge et al. 2022) with default parameters to order and orient contigs against the *D. melanogaster* release 6 reference genome (NCBI accession number: GCF_000001215.4). Gaps between adjacent contigs were filled with 100 Ns, resulting in 5,100 Ns in total (51 gaps) in the final assembly. Sequences corresponding to the seven major chromosome arms (2L, 2R, 3L, 3R, 4, X, Y) were then extracted manually. Assembly completeness was evaluated with compleasm v0.2.8 (Huang and Li 2023), an implementation of BUSCO, using the Diptera lineage dataset (diptera_odb10). The assembly showed very high completeness: 99.97% of the expected single-copy orthologs were complete (3,276 single-copy and 8 duplicated), and only one (0.03%) was missing. The missing ortholog (34597at7147), annotated as a Kelch repeat type 1 protein (*kelch-like family member 10* gene), is located on an unplaced scaffold (Unmapped Scaffold 8) in the *D. melanogaster* reference genome. Its absence from our final assembly therefore likely reflects the exclusion of unplaced sequences during chromosome-level scaffolding rather than incomplete assembly.

### Annotation of TEs

We identified candidate TEs with Earl Grey v5.1.0 (Baril et al. 2024) using the *Drosophila* repeat library (-r drosophila) and validated these annotations by alignment to a well-curated library of canonical *Drosophila* TE sequences from the Bergman Lab GitHub repository (v10.2; https://github.com/bergmanlab/drosophila-transposons). Specifically, we ran BLAST+ (Camacho et al. 2009) with Earl Grey annotations as queries against the canonical TE library, using the parameters -perc_identity 80 and -evalue 1e-5, following (Wicker et al. 2007). These yielded 836 TEs. To improve accuracy and reduce redundancy, the filtered annotations were then manually curated by inspecting sequence alignments, genomic coordinates, and TE boundaries. For example, when overlapping alignments belonged to the same TE family, only the best alignment (lowest e-value, then highest sequence identity) was retained, as such overlaps likely represented fragmented annotations of a single insertion. Because we are interested in identifying the impact of euchromatic TEs on euchromatic genes, we filtered out TEs that are in heterochromatic regions of the genome (using epigenetically defined coordinates in Riddle et al. 2011; Lee and Karpen 2017) or on the 4^th^ chromosome, yielding 643 euchromatic TEs.

### Categorization of euchromatic genes according to TE status

Gene annotations for the *w*¹¹¹⁸ assembly were generated by lifting over the *D. melanogaster* release 6 reference annotation (NCBI accession number: GCF_000001215.4) with Liftoff v1.6.3 using default parameters (Shumate and Salzberg 2021). Using these annotations, we classified euchromatic genes into three categories: (i) TE-adjacent genes, with at least one intergenic TE within 20 kb upstream or downstream; (ii) genes with intronic TEs, with at least one TE located within an intron; and (iii) background genes, with no TE within the gene span or within 20 kb upstream or downstream. Genes with TEs overlapping exons were excluded from downstream analysis. For TE-adjacent genes, we calculated the shortest genomic distance between the nearest TE and the gene boundaries. In total, the dataset included 3,045 genes, 2,724 TE-adjacent genes, and 321 genes overlapping with TEs.

### Estimation of mean and variability of gene expression

We obtained the processed single-nucleus RNA-seq data for 13 tissues (antenna, haltere, leg, proboscis and maxillary palps, wing, body, body wall, head, heart, gut, ovary, testis and male reproductive glands) from the Fly Cell Atlas (https://www.flycellatlas.org; Li et al. 2022). We chose these tissues because they were sampled from the *w*¹¹¹⁸ strain; fat body, oncocyte, and tracheal nuclei were excluded because they were isolated by FACS from GAL4 > UAS–nuclear-GFP lines with different genetic backgrounds. The Fly Cell Atlas processed the 10x Genomics data using the Nextflow VSN pipeline, which included preprocessing, normalization, doublet removal, batch correction, and clustering; cell-type annotations were curated by tissue experts (Li et al. 2022). We used the tissue-specific 10x Genomics Loom files (s_fca_biohub_*_10x.loom), comprising the Stringent datasets for all samples. Consistent with previously reported gene-length bias in single-nucleus RNA-seq data (Chamberlin et al. 2024; Kuo et al. 2024), total gene span was positively correlated with mean expression in all 13 tissues (*Spearman correlation test, ρ* = 0.150–0.608, *p* < 0.05, **Figure S14**). In contrast, the correlations between gene span and expression noise were much weaker and varied in directions across tissues (*Spearman correlation test, ρ* = −0.212 to 0.118, *p* < 0.05, **Figure S15**).

For each tissue, cells were filtered using the quality-control module of pathway and gene set overdispersion analysis (PAGODA; Fan et al. 2016), which fits cell-specific error models to single-cell count data to estimate dropout and amplification biases on the magnitude of gene expression. Because lowly expressed genes are more susceptible to technical dropout and sampling noise in single-nucleus data, their expression levels and noise estimates are unreliable. We therefore removed genes with low expression in each tissue. For tissues with corresponding modENCODE RNA-seq data (head, gut, body wall, proboscis and maxillary palps, ovary, and testis; modENCODE Consortium et al. 2010; Brown et al. 2014), we removed genes falling within the lowest expression bins (RPKM ≤ 4). For the remaining tissues, we used a machine-learning approach to predict and exclude lowly expressed genes. Specifically, a random forest classifier was trained on the tissues with modENCODE data, using each gene’s modENCODE-based classification as the response and its mean expression and expression variability in the Fly Cell Atlas data as predictors, implemented in the R packages caret (Kuhn 2008) and randomForest (Liaw and Wiener 2002). Model performance was evaluated using five-fold cross-validation, receiver operating characteristic (ROC) analysis, the area under the ROC curve (AUC) (**Figure S18**). The trained model was then applied to the remaining tissues to classify each gene as lowly expressed or not, and lowly expressed genes were removed from downstream analysis. The number of genes after filtering for each tissue can be found in **Table S1.**

For each tissue or cell type, a gene’s mean expression was calculated as its average expression across all cells. Quantifying expression noise is challenging because expression variability depends strongly on mean expression: genes with higher mean expression typically show greater absolute variance (Eling et al. 2019; Chen et al. 2026), which we also observed (**Figure S4**), making direct comparisons of variance across genes difficult and potentially misleading (Vallejos et al. 2017; Hafemeister and Satija 2019). We therefore quantified expression noise using the Fano factor, defined as σ²/μ, where σ² and μ are the variance and mean of a gene’s expression across cells. By normalizing variance by the mean, the Fano factor reduces the influence of mean expression, which is confirmed by our analysis (**Figure S4**), and provides a more comparable measure of variability across genes with different expression levels (Eling et al. 2019; Chen et al. 2026). Genes with a mean expression of zero was excluded from the analysis because their Fano factor is undefined.

### Annotation of gene properties

For each gene, we quantified expression specificity across cell types using *τ_g_* (Yanai et al. 2005):

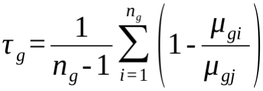

where *µ_gj_* is the mean expression of gene g in cell type j, and *n_g_* is the number of cell types for gene g. Missing values were omitted, and observed zeros were retained. Local gene density was quantified as the number of neighboring genes within 20 kb of the focal gene (Transcript Start Site, TSS).

To quantify the number of TATA-boxes for each gene, we scanned the new *D. melanogaster w*¹¹¹⁸ genome assembly for matches to the TATA-binding protein motif MA0108.2, supplied in MEME format, using the MEME Suite FIMO website (https://meme-suite.org/meme/tools/fimo; version 5.5.9; Grant et al. 2011). FIMO scanned both DNA strands and retained motif matches with a site-level *p*-value < 10⁻⁴. A gene was classified as having a predicted promoter TATA box if it has at least one retained match that occurred within 100 bp upstream of its annotated TSS.

Gene lethality annotations were obtained from the genotype–phenotype record in FlyBase release FB2026_03 (https://flybase.org/downloads/bulkdata; accessed on Nov 13, 2026), and only genes that were annotated as lethal, viable, and partially lethal were retained. We then identified the allele symbols (FBgn) from the Alleles-Genes dataset. Only one-to-one gene–phenotype pairs were retained for the following analysis. The proportions of annotated genes classified as lethal or partially lethal were compared between intergenic TE-adjacent and background genes using two-sided Fisher’s exact tests.

### Estimation of relative TE Age

To infer the relative ages of TEs, we leveraged the fact that each TE copy begins accumulating mutations after inserting into a new genomic location, and younger TEs should therefore have accumulated fewer mutations and have sequence similarity to more TE copies. We generated a multiple-genome alignment in reference-free mode using our *w*¹¹¹⁸ assembly and 12 wildtype genome assemblies from (Chakraborty et al. 2019; NCBI BioProject PRJNA418342), followed by using Pannagram (Igolkina et al. 2025) to construct “connections” between TE insertions based on sequence similarity. Structural variants were identified from this alignment, and TEs among them were annotated using the canonical *Drosophila* TE library from the Bergman Lab GitHub repository (v10.2; https://github.com/bergmanlab/drosophila-transposons). Two TEs were considered similar if they shared at least 85% alignment coverage and at least 85% sequence identity. Based on these pairwise similarities, we constructed a similarity graph in which hubs were defined as groups of at least three mutually similar (**Figure S16)** TEs. A hub was assigned to a TE family or superfamily when more than 95% of its TEs belonged to the same classification. To capture asymmetric similarity, such as between a truncated copy and a full-length element, directed edges were drawn from a query TE to a reference TE when more than 85% of the query aligned to the reference but the reciprocal alignment did not meet this criterion.

### Identification of causes of varying TE-associated changes in expression noise

Candidate gene lists were gathered from Lin et al. 2024. Within each tissue, genes were ranked by mean expression from lowest to highest, with higher ranks indicating higher expression. Only genes with expression measurements in all 13 tissues were included in the analysis. Tissues were divided into two groups according to whether genes adjacent to intergenic TEs showed significantly higher expression noise than background genes (*Mann–Whitney U test*, *p* < 0.05; **Table S3**). For each gene, we calculated a z-score comparing its expression ranks between tissues with and without a significant TE-associated increase in expression noise: 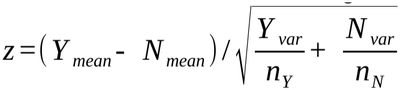, where Y and N indicate tissues with and without a significant TE-associated increase in expression noise, respectively; *Y_mean_, N_mean_* denote the mean of the expression ranks in Y or N group; *Y_var_, N_var_* are the variance of the expression ranks in Y or N group; and *n_Y_,n_N_* denote the number of tissues in the corresponding group. Positive statistics indicate higher expression ranks, and thus higher expression, in tissues showing a significant TE-associated increase in expression noise. For each candidate-gene category, the distribution of z-scores was compared with that of background genes using a two-sided Kolmogorov–Smirnov test. Background genes excluded all genes belonging to any candidate-gene category. We additionally pooled *Su(var)s*, heterochromatin proteins, and H3K9me2/3-promoting enzymes into a heterochromatin-enhancing gene set, and *E(var)s* and H3K9me2/3-inhibiting enzymes into a heterochromatin-weakening gene set.

## Data Availability

All raw and processed sequencing data and genome assemblies generated in this study have been submitted to the NCBI BioProject database (https://www.ncbi.nlm.nih.gov/bioproject/) under accession number PRJNA1571054.

## Acknowledgement

We thank Hongjie Li for kindly sharing the w1118 strain used by the FlyCell Atlas. We appreciate the University of California High-Throughput Genomics Facility and High-Performance Cluster at the University of California, Irvine for sequencing and computational resources. Finally, we greatly appreciate Arthur Lander, Kai Silkwood, and the Lee lab for helpful discussion and Yuheng Huang, Jae Choi, Chin-ho Chang, and Zita Gao for critical reading of the manuscript. This work is supported by NIH R35GM142494 to Y.C.G.L.

