## Supplementary Figures for "Transposable elements alter the variability rather than the mean of adjacent gene expression in *Drosophila*"

**Figure S1. Composition and genomic distribution of euchromatic TEs in $w^{1118}$.** Distribution of annotated euchromatic TEs across chromosomes (A) and genome locations (B). (C) The Composition of TEs by TE class and family (represented by different colors). (D) Distances between intergenic TEs and their nearest genes for those that are within 50 kb to each other. Bars are colored according to TE class.

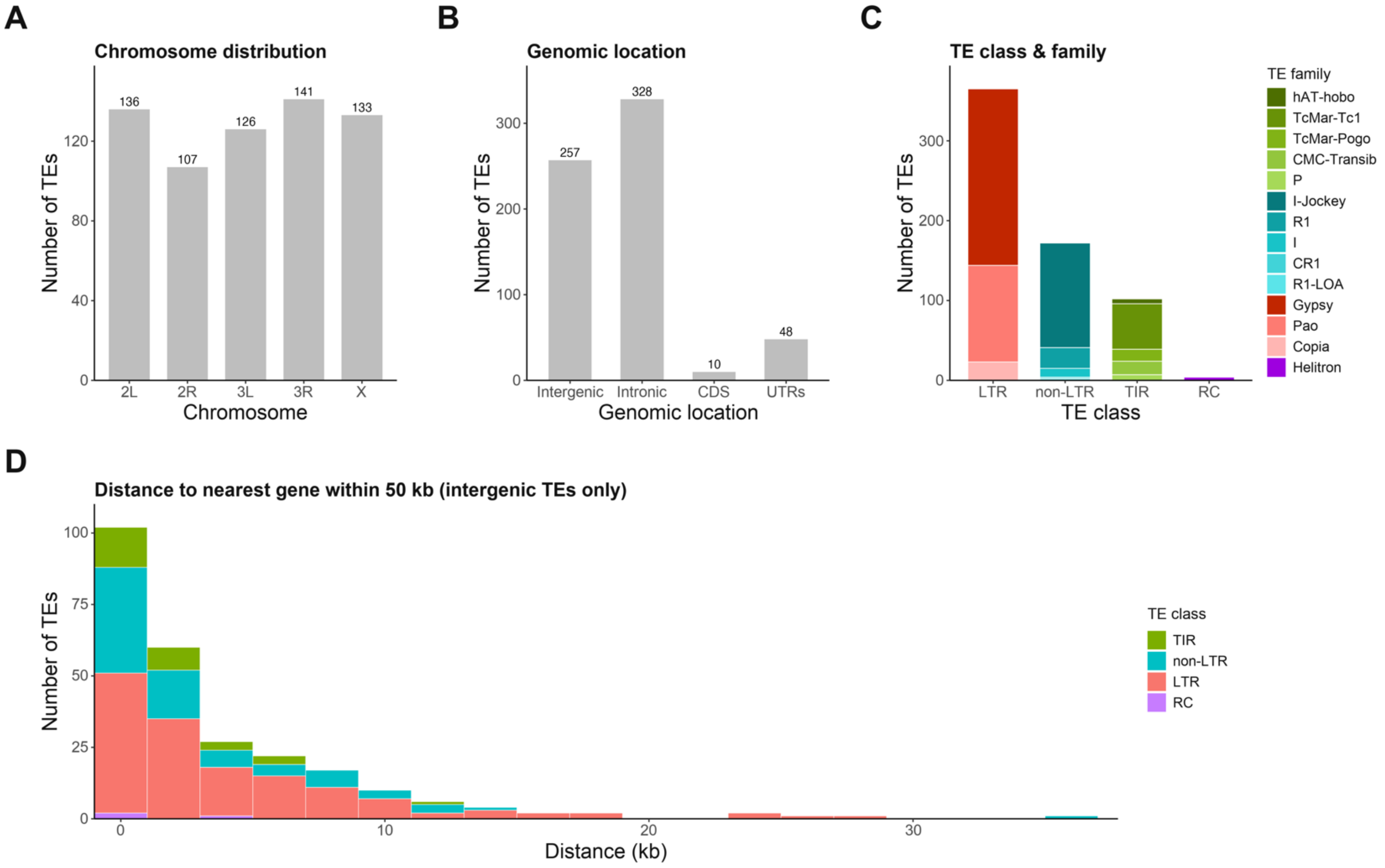

**Figure S2. Distributions of mean gene expression for 13 adult tissues.** Each panel shows, for one tissue, the distribution of log-transformed mean expression for three groups of genes: background genes (gray), genes adjacent to intergenic TEs (dark green), and genes harboring intronic TEs (light green). Mean expression of genes adjacent to intergenic TEs did not differ significantly from that of background genes in any tissue (*Mann-Whitney U tests;* ns, not significant, *, $p < 0.05$, **, $p < 0.01$, ***, $p < 0.001$), whereas genes harboring intronic TEs had significantly higher mean expression than both groups in all tissues. Refer to Table S1 for exact *p-values.*

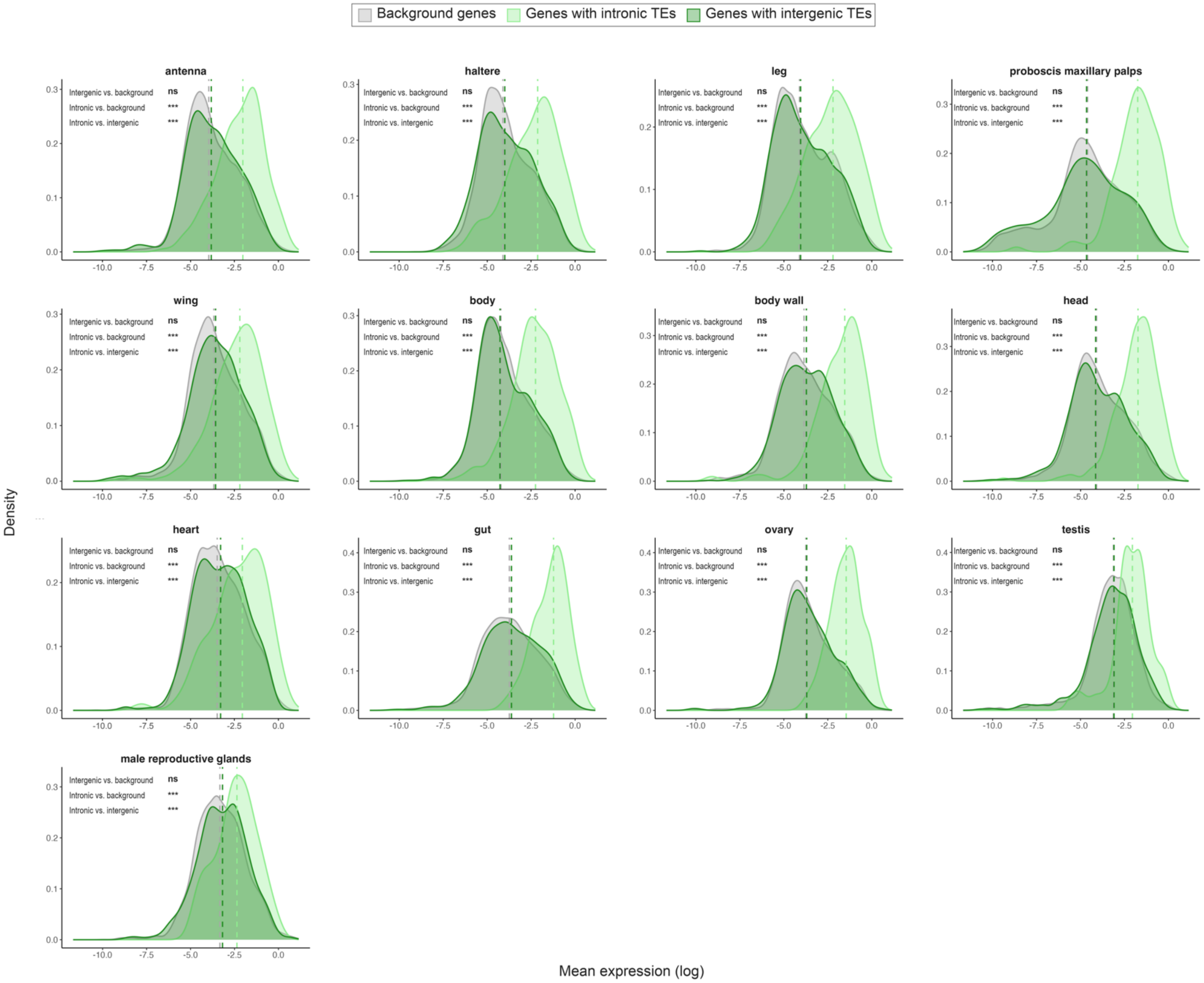

**Figure S3. Proportion of genes adjacent to intergenic TEs and background genes removed as lowly expressed.** Bars show the percentage of genes filtered out in each tissue for genes adjacent to intergenic TEs (green) and background genes (gray). Brackets indicate within-tissue comparisons between the two groups (*Fisher’s exact test*, ns, not significant, *, $p < 0.05$, **, $p < 0.01$, ***, $p < 0.001$).

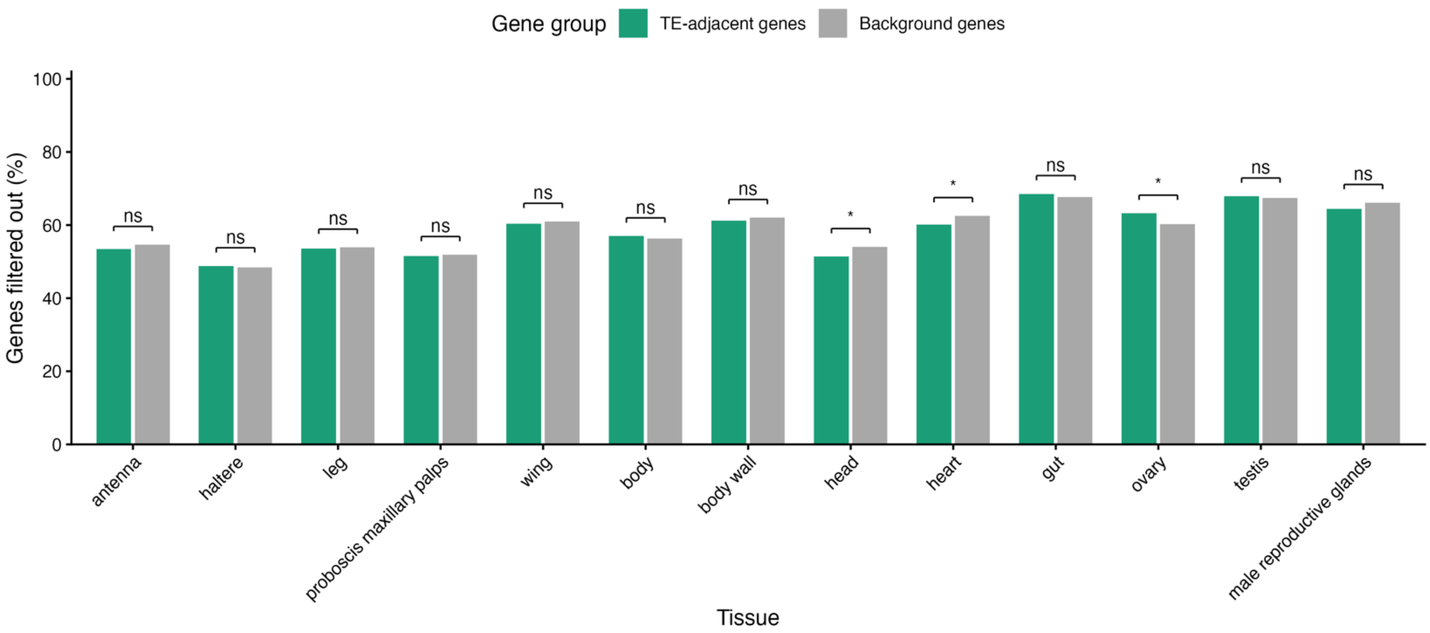

**Figure S4. Dependence of different expression noise measures on mean expression.** The coefficient of variation (CV; standard deviation/mean) and the Fano factor (variance/mean) are plotted against mean expression, using data before PAGODA correction. Each point represents a gene in the head tissue. The CV declines more steeply with increasing mean expression than the Fano factor does.

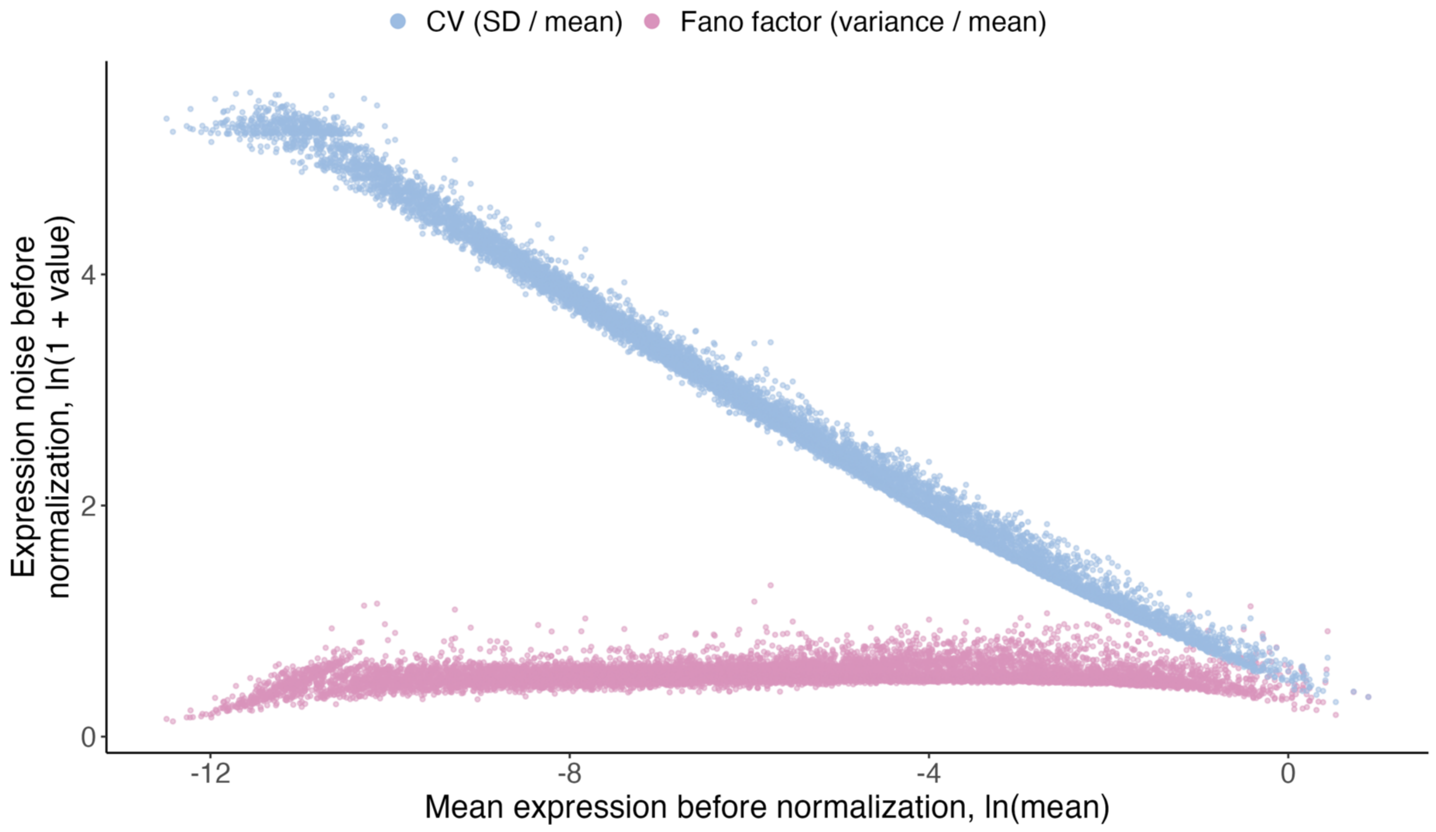

**Figure S5. Distributions of expression noise for 13 adult tissues.** Each panel shows, for one tissue, the distribution of log-transformed Fano factor for three groups of genes: background genes (gray), genes adjacent to intergenic TEs (dark green), and genes harboring intronic TEs (light green). Expression noise of genes adjacent to intergenic TEs is significantly higher than that of background genes in multiple tissues (*Mann-Whitney U tests;* ns, not significant, *, $p < 0.05$, **, $p < 0.01$, ***, $p < 0.001$), as are genes with intronic TEs. Refer to Table S3 for exact *p-values*.

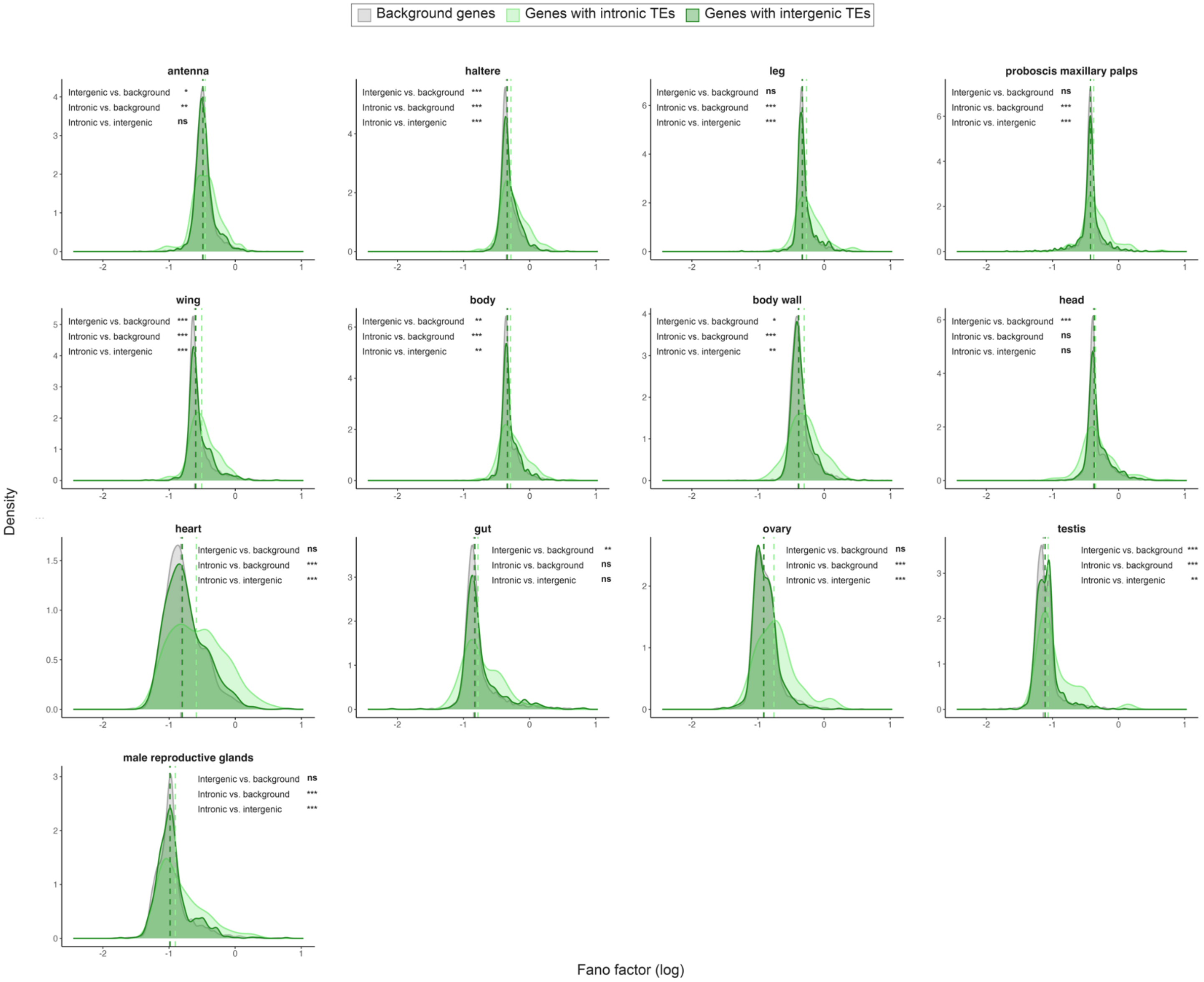

**Figure S6. Expression noise of genes with upstream or downstream intergenic TEs across 13 tissues.** Distributions of expression noise (Fano factor) are shown for background genes (gray), genes with upstream intergenic TEs (purple), and genes with downstream intergenic TEs (blue). Points represent individual genes (jittered), and black crossbars indicate group medians. Brackets indicate pairwise comparisons within each tissue (*Mann-Whitney U test*; ns, not significant, *, $p < 0.05$, **, $p < 0.01$, ***, $p < 0.001$).

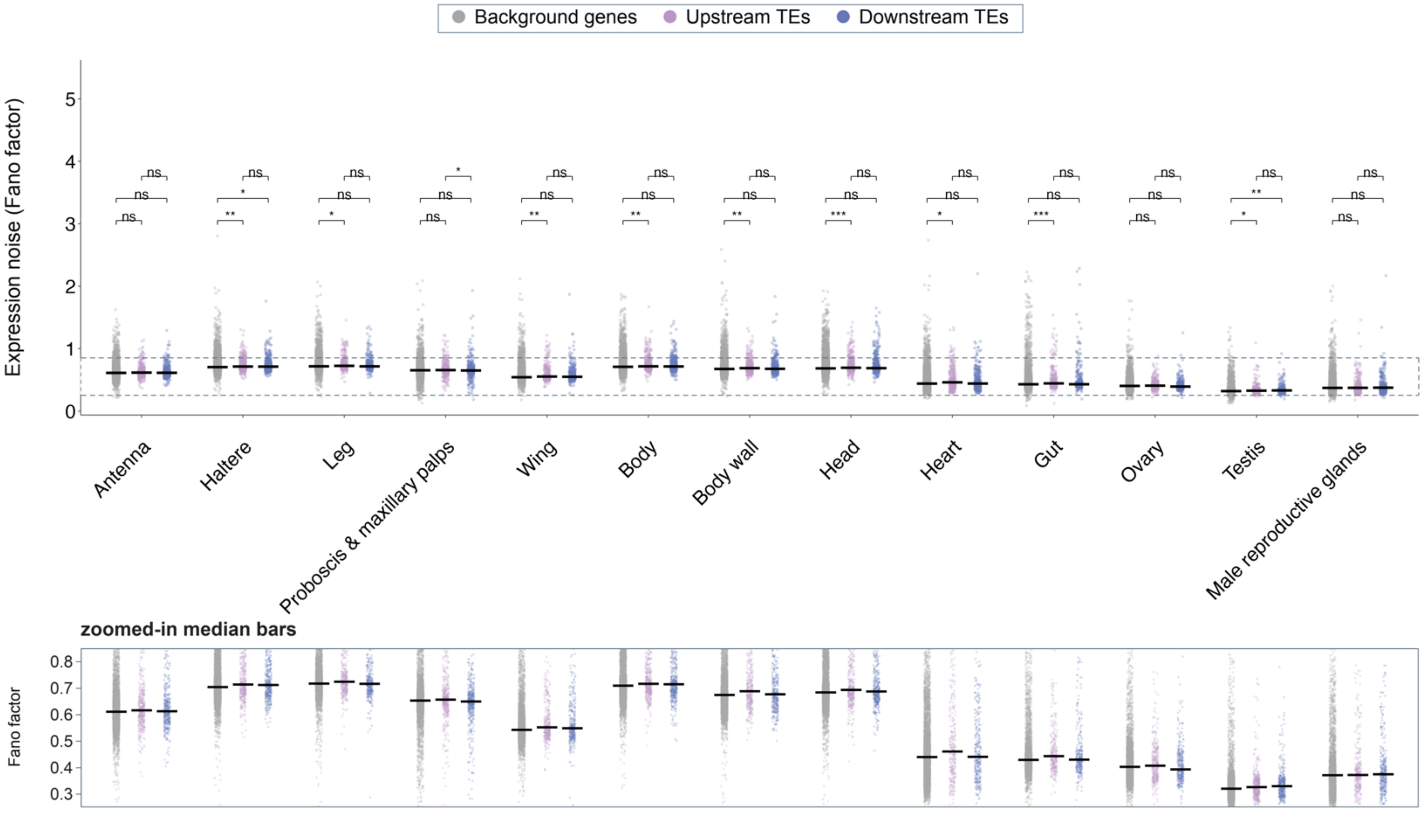

**Figure S7. Associations between distance to the nearest TE and expression noise.** Each point represents a gene, with its Fano factor plotted against the distance to its nearest TE within 20 kb. Each tissue panel reports S*pearman’s correlation coefficient* and its *p-value*.

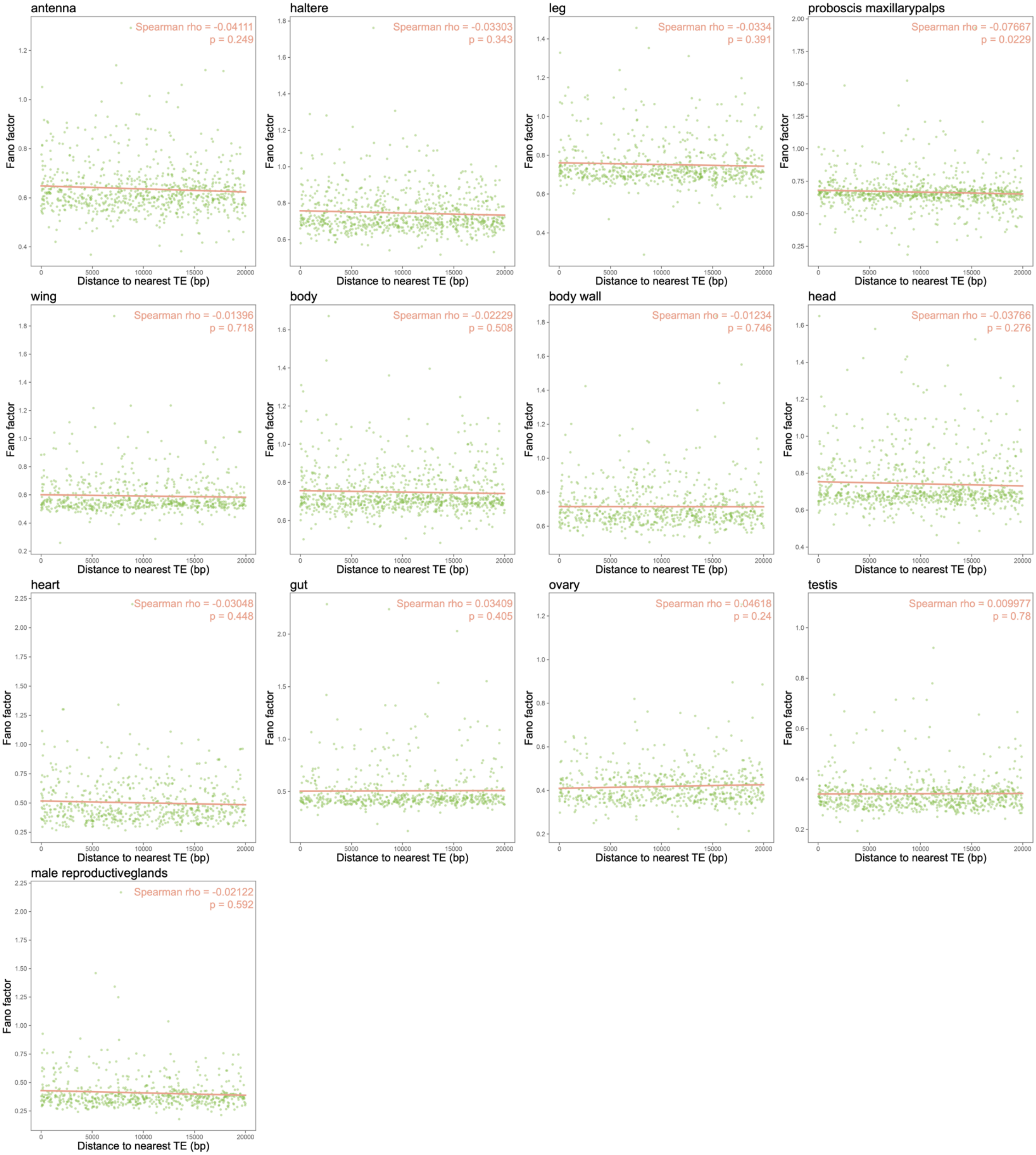

**Figure S8. Expression noise of genes with one versus two or more intergenic TEs within 20 kb.** In each tissue, boxplots summarize the distributions of Fano factors for the two groups, and points represent individual genes. Sample sizes and *p-values* from *Mann–Whitney U tests* are shown for each tissue.

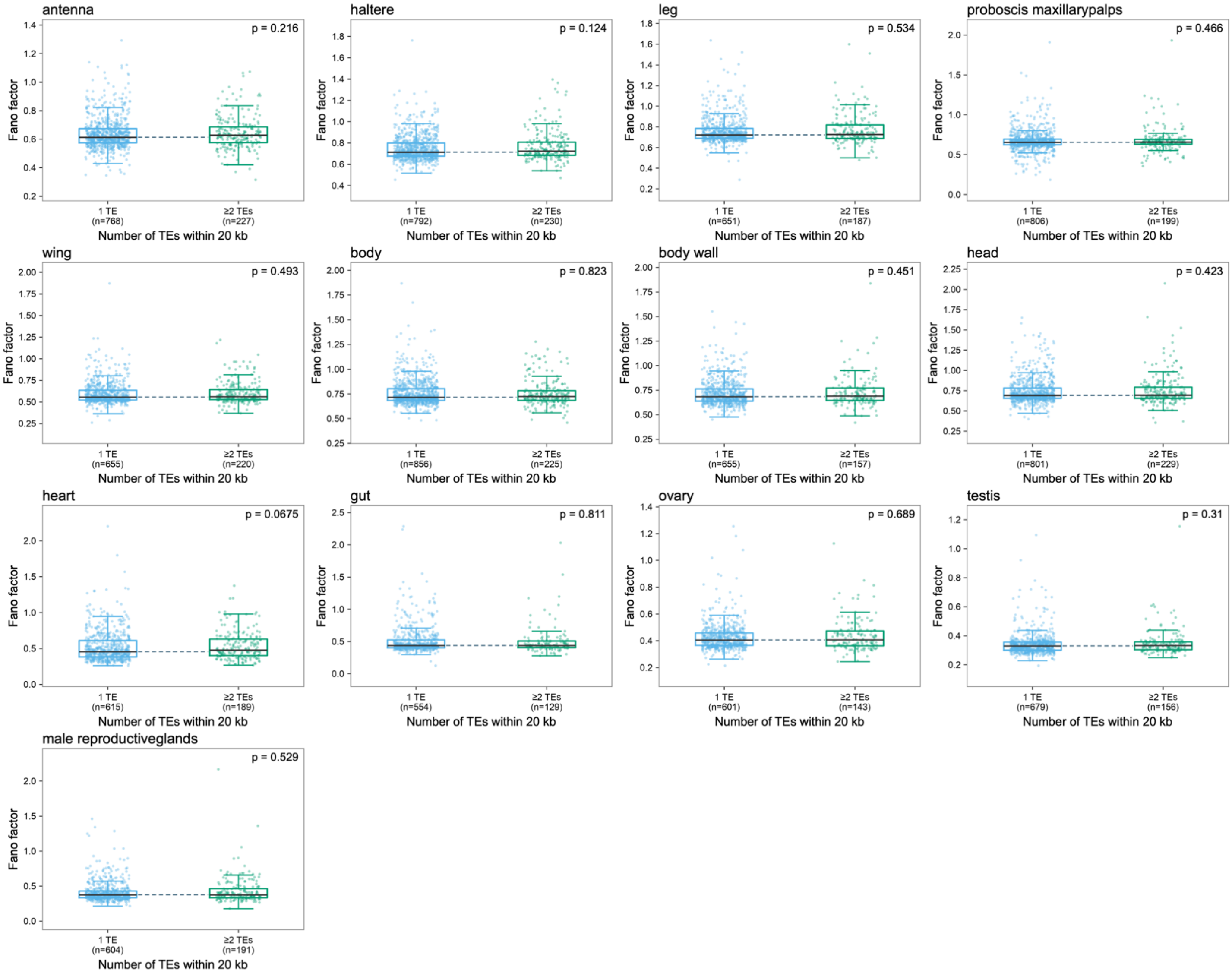

**Figure S9. Frequency of predicted promoter TATA boxes in genes adjacent to intergenic TEs and background genes.** Bars show, for each tissue, the percentage of genes with a predicted TATA box in their promoter for genes adjacent to intergenic TEs (green) and background genes (gray). Brackets indicate within-tissue comparisons between the two groups (*Fisher’s exact test*: ns, not significant, *, $p < 0.05$, **, $p < 0.01$, ***, $p < 0.001$).

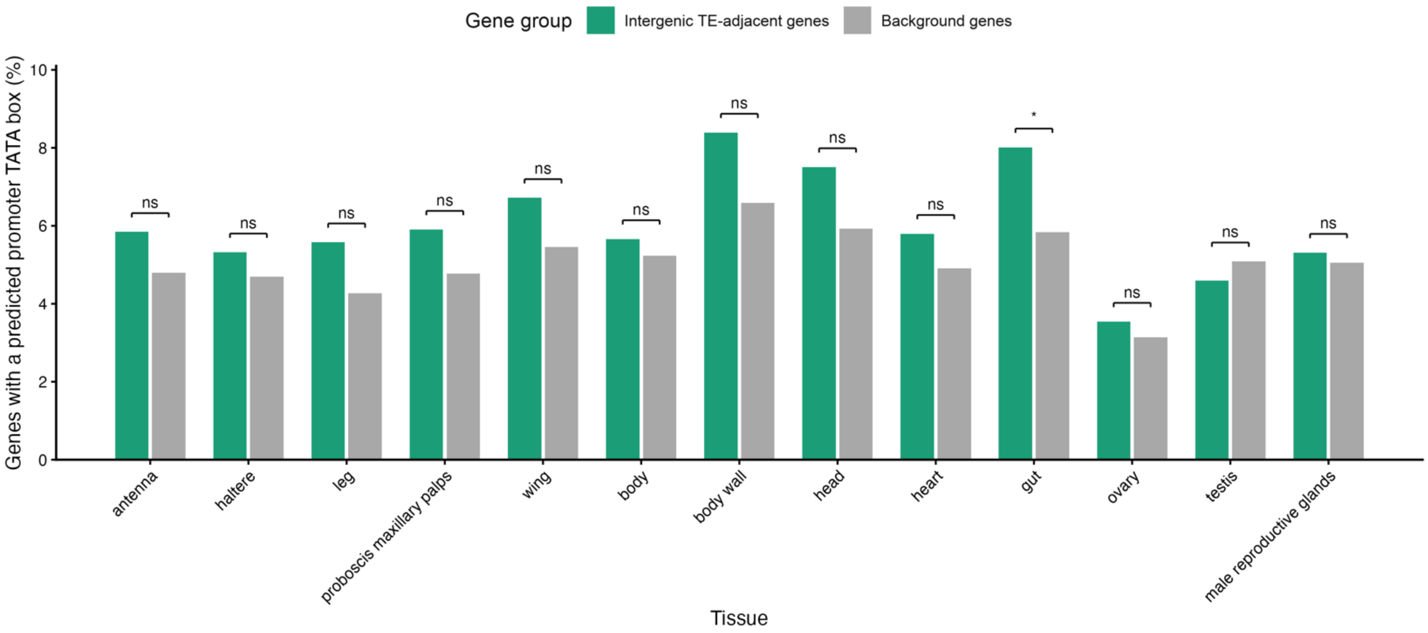

**Figure S10. Local gene density around intergenic TE-adjacent and background genes.** Local gene density is quantified as the number of neighboring genes within 20 kb on either side of each focal gene’s transcription start site (TSS).

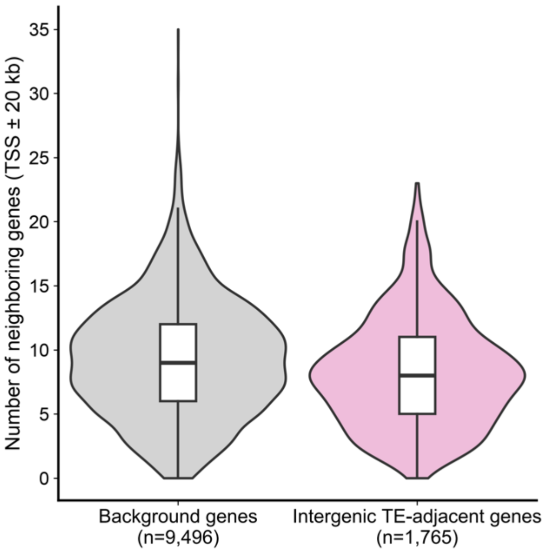

**Figure S11. Cell-type specificity of intergenic TE-adjacent genes and background genes.** Violin plots show the distribution of cell-type specificity ($\tau$) across genes, with higher $\tau$ values indicating more restricted expression across cell types. The embedded boxplots summarize each group, and the bracket shows the *p-value* for the group comparison based on the *Mann-Whitney U test* (ns, not significant, *, $p < 0.05$, **, $p < 0.01$, ***, $p < 0.001$).

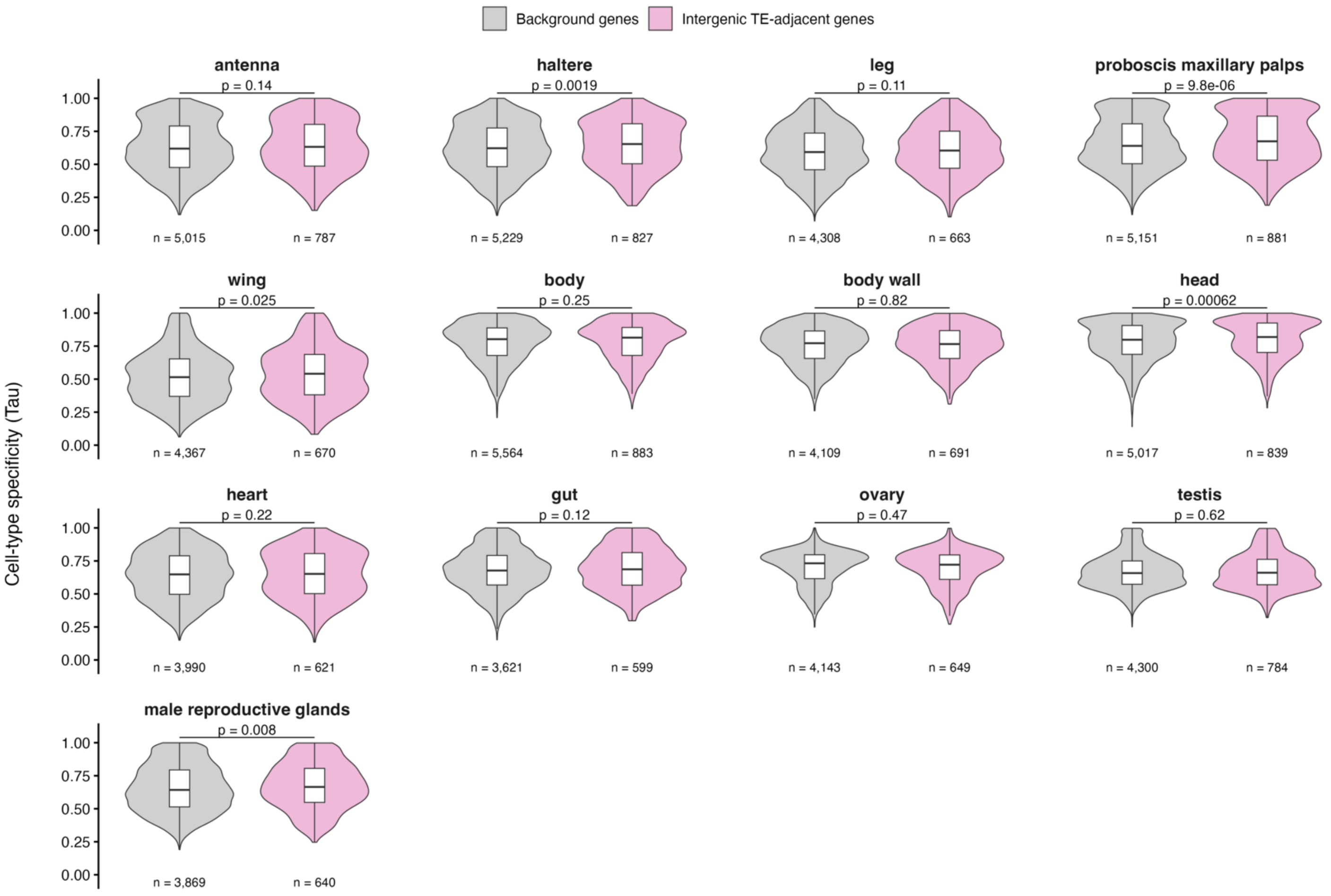

**Figure S12. Distribution of relative changes in mean expression across cell types in 13 tissues.** Relative change was calculated as (median mean expression of intergenic TE-adjacent genes − median mean expression of background genes) / median mean expression of background genes. Dashed grey lines indicate zero change, and solid colored lines indicate observed tissue medians. Each panel reports the median, mean, and p-value from a one-sample Wilcoxon signed-rank test against zero.

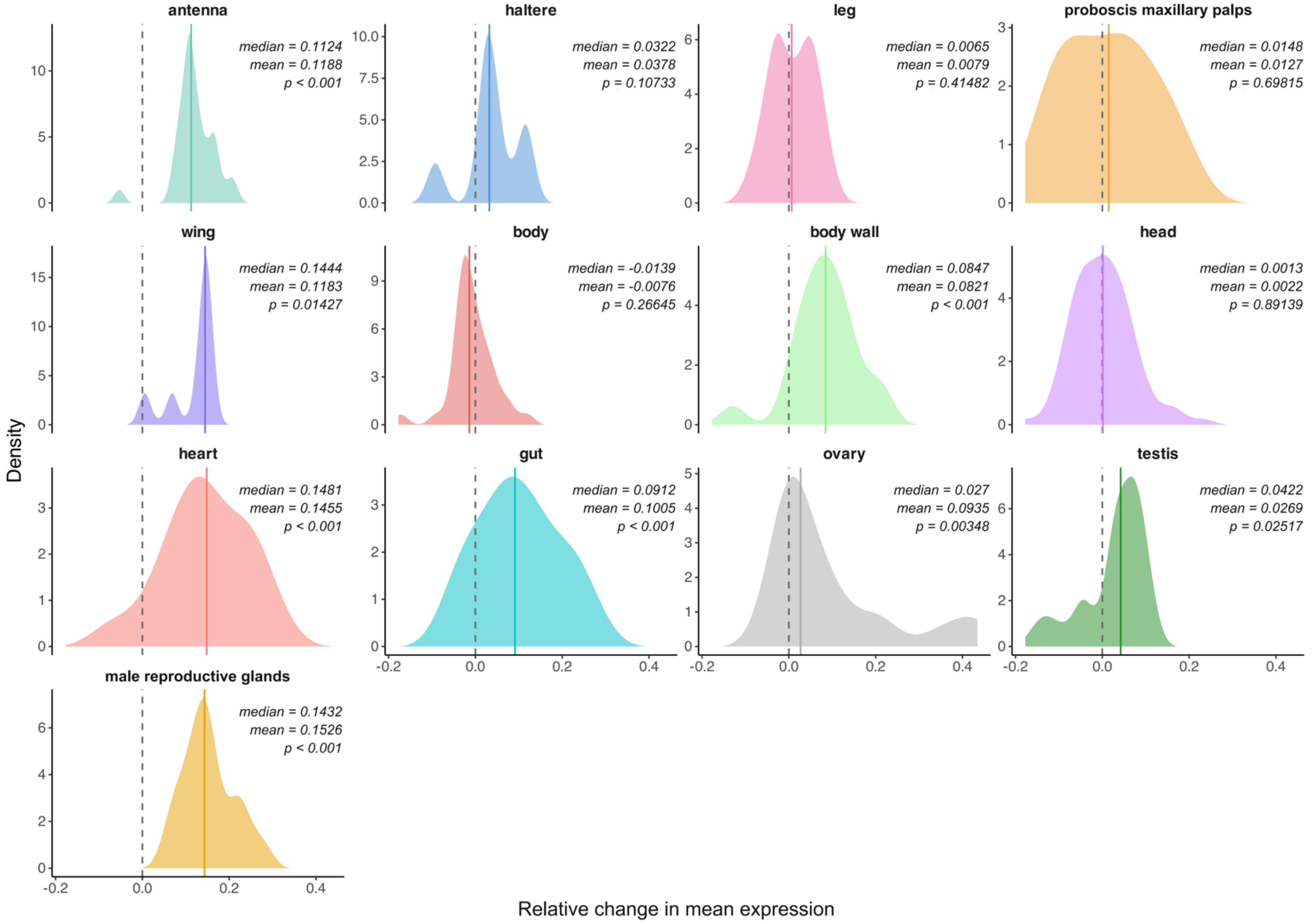

**Figure S13. (A) Total gene length and (B) Total intron length for intronic, intergenic, and background genes.** Points represent tissue-specific medians for each gene group, and lines connect medians from the same tissue across groups. Brackets indicate comparisons between the two groups (*Mann-Whitney U tests*; ns, not significant, *, $p < 0.05$, **, $p < 0.01$, ***, $p < 0.001$).

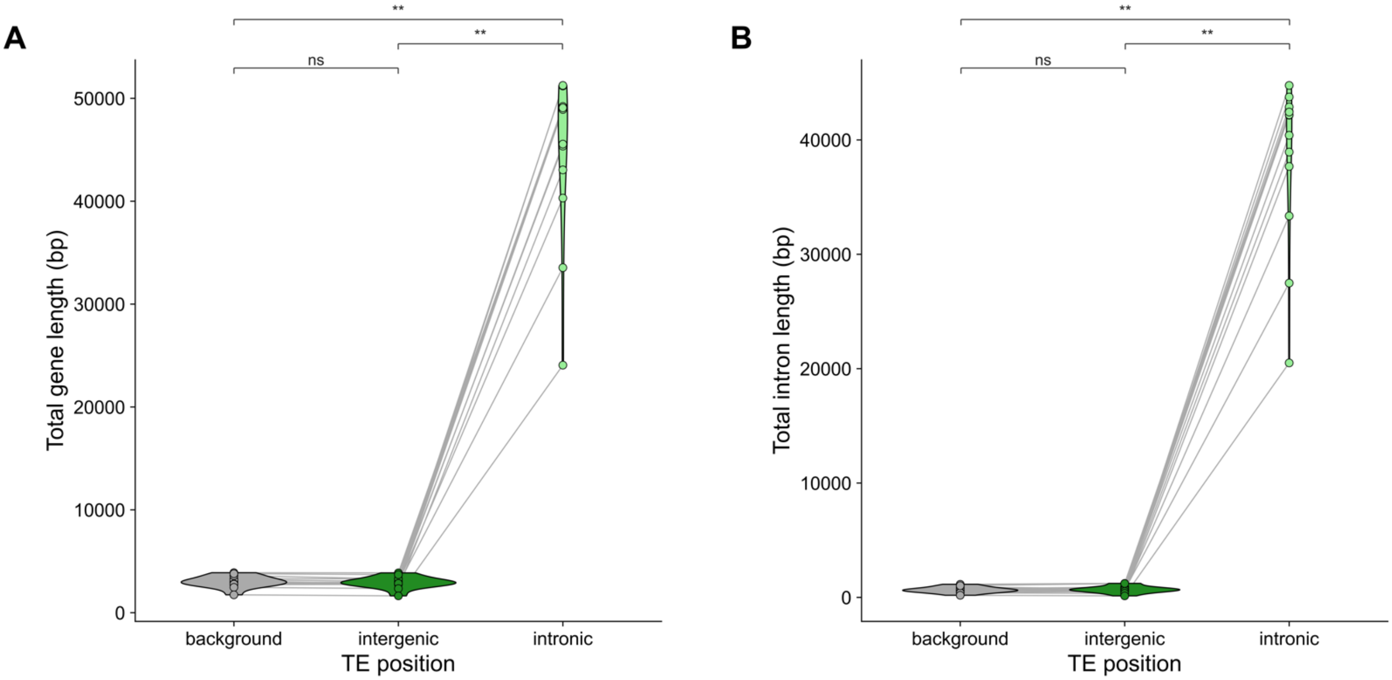

**Figure S14. Spearman rank correlation between gene length and mean expression.** Each panel reports Spearman’s ρ and p-value, and the purple line is the linear fit of standardized mean-expression rank on standardized gene-length rank. Within each tissue, ranks were centered at their mean and scaled by their standard deviation.

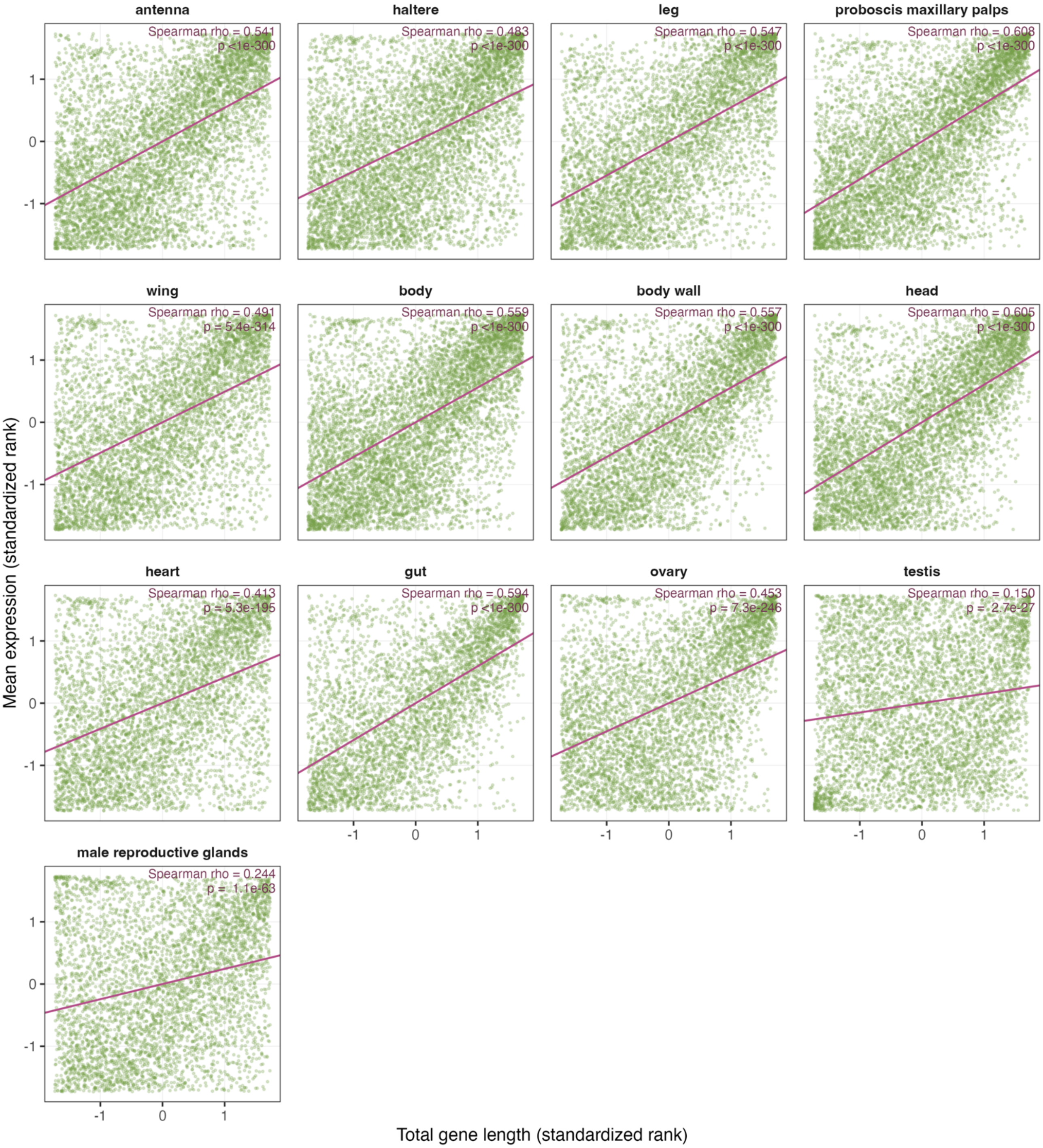

**Figure S15. Spearman correlation between gene length and expression noise.** Each panel reports Spearman’s $\rho$ and p-value, and the purple line is the linear fit of standardized Fano-factor rank on standardized gene-length rank. Within each tissue, ranks were centered at their mean and scaled by their standard deviation.

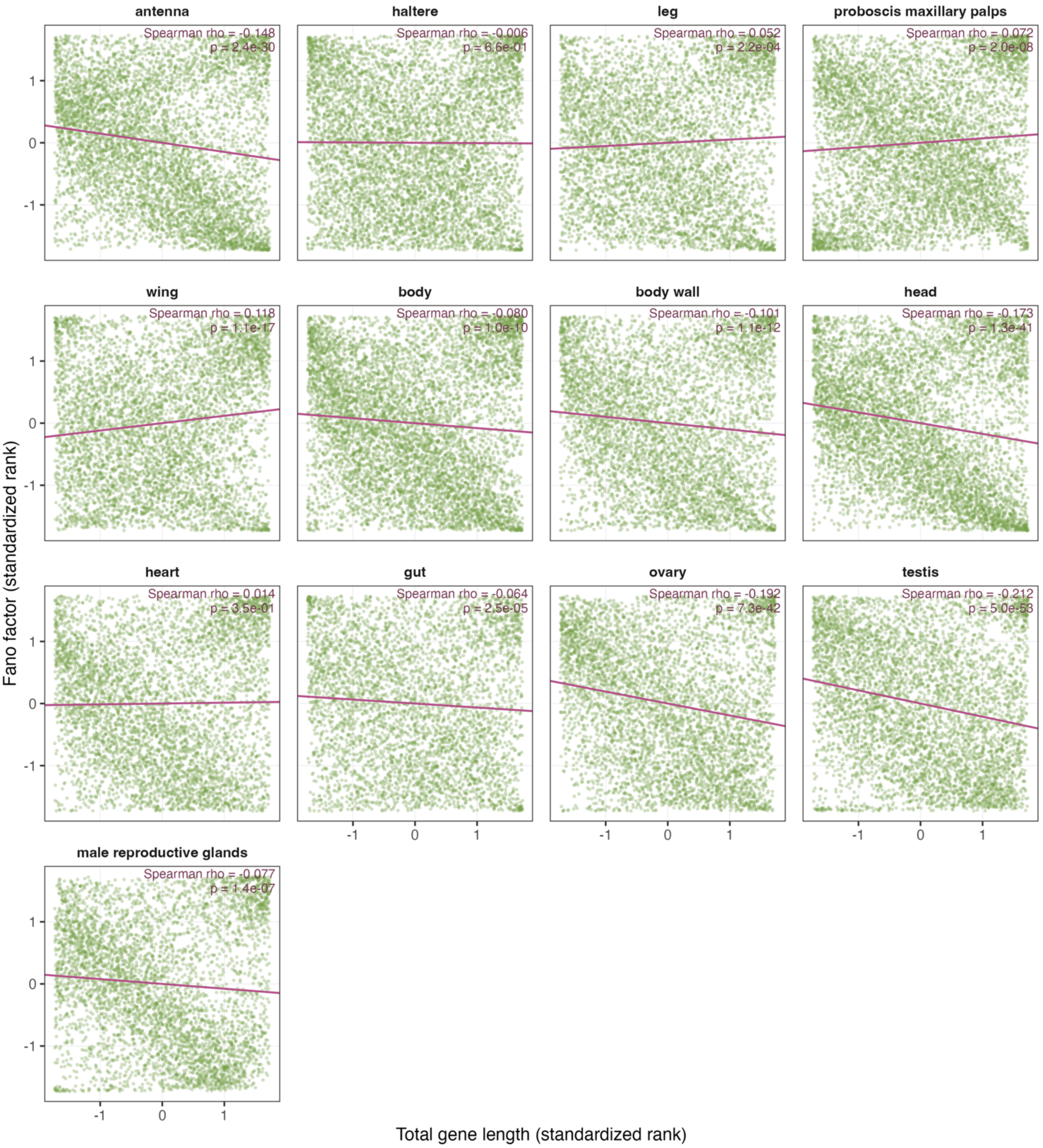

**Figure S16. Connection graph between TE insertions based on sequence similarity, colored by TE superfamilies.** Nodes represent clusters of TEs with similar sequences, with node size proportional to cluster size. Directed edges denote one-way sequence similarity, indicating nesting of one TE (arrow origin) within another TE (arrow end).

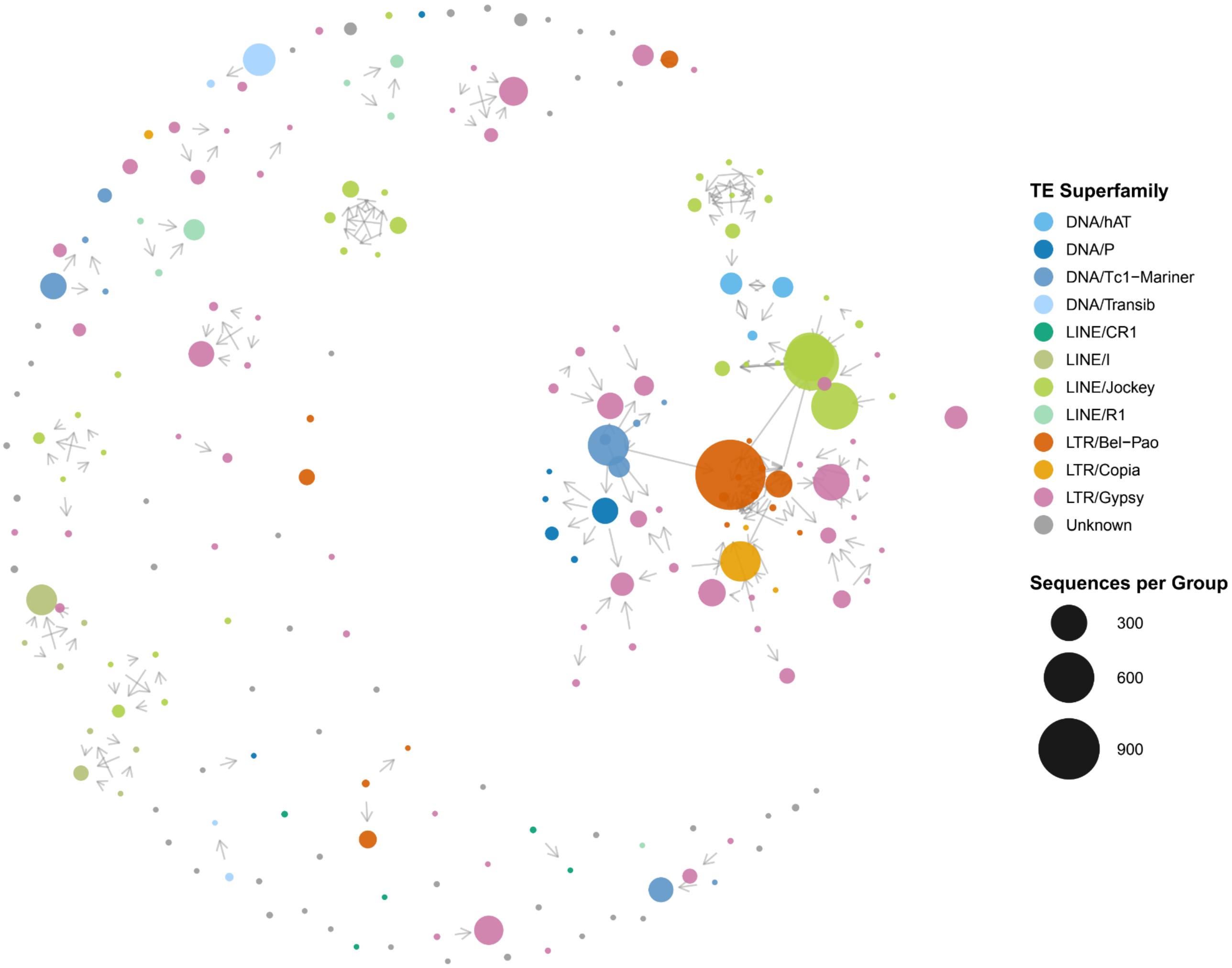

**Figure S17. Proportion of genes with lethal or partially lethal phenotypes among genes adjacent to intergenic TEs and background genes.** Phenotype annotations were obtained from FlyBase. The proportions of annotated genes were compared between the two groups using *Fisher’s exact tests* (ns, not significant, *, $p < 0.05$, **, $p < 0.01$, ***, $p < 0.001$).

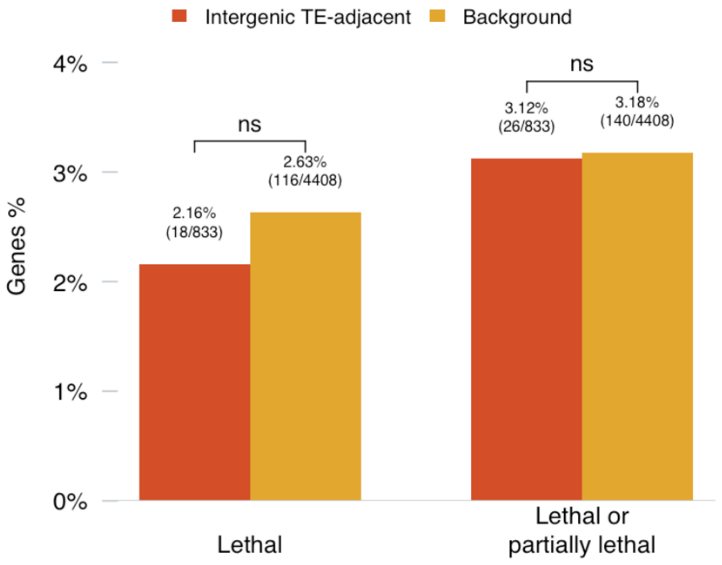

**Figure S18. Receiver operating characteristic (ROC) curve for the random forest classifier used to identify lowly expressed genes.** The curve plots the true-positive rate (sensitivity) against the false-positive rate across classification thresholds, and the dashed diagonal indicates chance performance. The area under the ROC curve (AUC) was 0.793 (95% CI, 0.790–0.796), indicating that the classifier assigned a higher score to a randomly selected positive gene than to a randomly selected negative gene about 79% of the time.

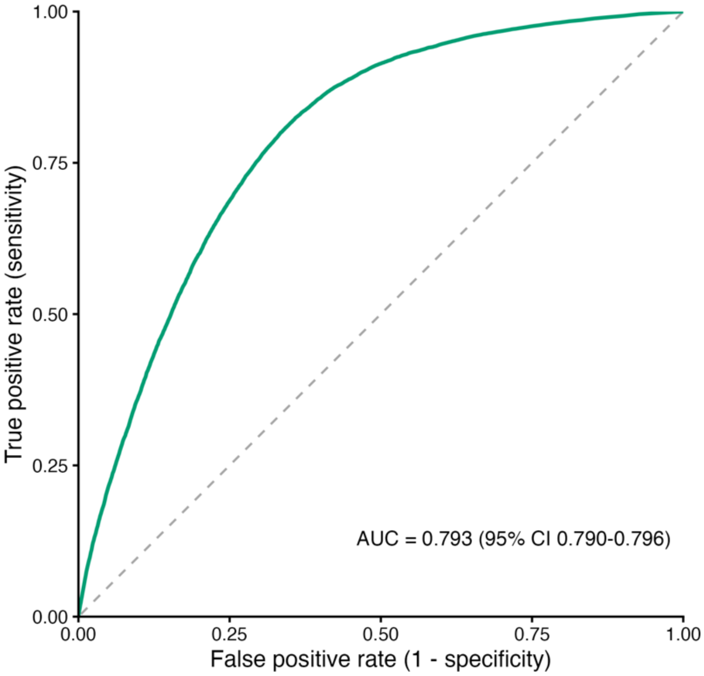
